# The origins of sex-biased gene expression across mammalian tissues

**DOI:** 10.64898/2026.12.16.774460

**Authors:** Shanie Landen, Janelle M. Ryan, Shihan Zhang, Xuqi Chen, Séverine Lamon, Michael N. Grzybowski, Karel Van Belleghem, Nicholas C. Lister, Paul D. Waters, Katrina M. Mirabito Colafella, Deanne H. Hryciw, Melinda R. Dwinell, Aron M. Geurts, Arthur P. Arnold, Vincent R. Harley

## Abstract

Mammalian tissues exhibit widespread sex differences in gene expression, contributing to sex differences in phenotypes and diseases. Their drivers are challenging to disentangle as sex chromosomes and gonadal hormones are intrinsically linked. Utilizing a novel *Sry*-modified rat model with varying sex chromosome complements and gonads, we define the causes of sex-biased gene expression across six tissues and delineate X and Y dosage effects on autosomal expression. We demonstrate that gonadal hormones predominantly drive sex-biased expression in most tissues, whereas sex chromosomes are the predominant driver in the spleen. Integration with mouse and human transcriptomic data reveals tissue- and species-specificity, highlighting distinct and conserved regulatory mechanisms. Our integrated map of sex-biased expression drivers provides a framework for understanding sex differences in disease, evolution, and genome regulation.

## Main Text

Sex differences occur in nearly all complex phenotypes (1) and diseases (2). Mammalian tissues display robust sex differences in gene expression (3–6), driven by a combination of sex chromosome complement (typically XX or XY), gonadal hormones (androgens, estrogens, progestogens), and their epigenetic regulation (1). Women’s health beyond reproduction remains understudied, and the extent to which hormones and sex chromosomes each contribute to sex differences in disease is largely unknown.

Sex chromosomes trigger the difference in gonad type, making the respective effects of gonadal hormones and sex chromosome genes on non-gonadal tissues difficult to disentangle. By experimentally separating these factors, the well-established Four Core Genotypes (FCG) mouse model provides biological insights into the drivers of sex differences across a range of traits and phenotypes (7). This model manipulates the *Sry* (sex-determining region Y) gene, generating mice with different combinations of sex chromosomes and gonads, including XX and XY mice, each with either ovaries or testes. Comparisons between these genotypes can reveal whether sex differences are driven by gonadal phenotype, sex chromosome complement, or interactions between these factors. We recently produced a complementary *Sry*-modified rat model with additional aneuploid genotypes, producing XX, XY and XYY rats with testes and XX, XY, XO and XXY rats with ovaries, extending the FCG model to separate X and Y dosage effects (8).

Here, we use this novel rat model to identify the sex chromosome and gonadal hormone drivers of sex-biased gene expression using RNA-sequencing across multiple adult tissues (skeletal muscle - tibialis anterior, kidney, spleen, prefrontal cortex (PFC), substantia nigra (SN), and lung tissue; n = 256), and integrate these results with FCG mouse model data (liver (9), spleen (10), lung (11), and hippocampus (12); n = 111 samples), and with human data from the Genotype-Tissue Expression (GTEx) Project v11 (n = 103-803 individuals per tissue)(13) (Fig. S1). We identify sex chromosome and gonadal hormone driven sex-biased gene expression unique and shared between tissues and species, providing insight into the conservation of biological mechanisms. By comparing rats with the same type of gonad but different numbers of X or Y chromosomes, we identify X and Y dosage effects upon autosomal genes. We characterize transcription factors and sex-linked chromatin modifiers associated with hormone- and sex chromosome-driven sex-biased gene expression. By comparing X-chromosome inactivation escapees across tissues and species, we identify candidates contributing to sex-biased gene expression. By integrating these data with genome-wide association study (GWAS) risk loci, we identify whether gonadal hormones or sex chromosomes drive sex-biased expression of genes linked to disease risk. We extend previous work by disentangling the hormonal and chromosomal origins of sex differences in gene expression across tissues and species, separating gonadal hormone and sex chromosome effects in rats and mice, resolving X from Y dosage effects in rats, and integrating these with sex-biased gene expression in humans.

### Drivers of sex-biased expression across eight tissues and three mammalian species

Drivers of sex-biased gene expression were measured in six rat tissues and four mouse tissues with sex chromosomal variation, which were integrated with data from eight human tissues. Hormone and sex chromosome driven gene expression is present in all tissues and is mediated by sex-linked chromatin regulators, hormone receptor transcription factors, and X-chromosome inactivation escapees.

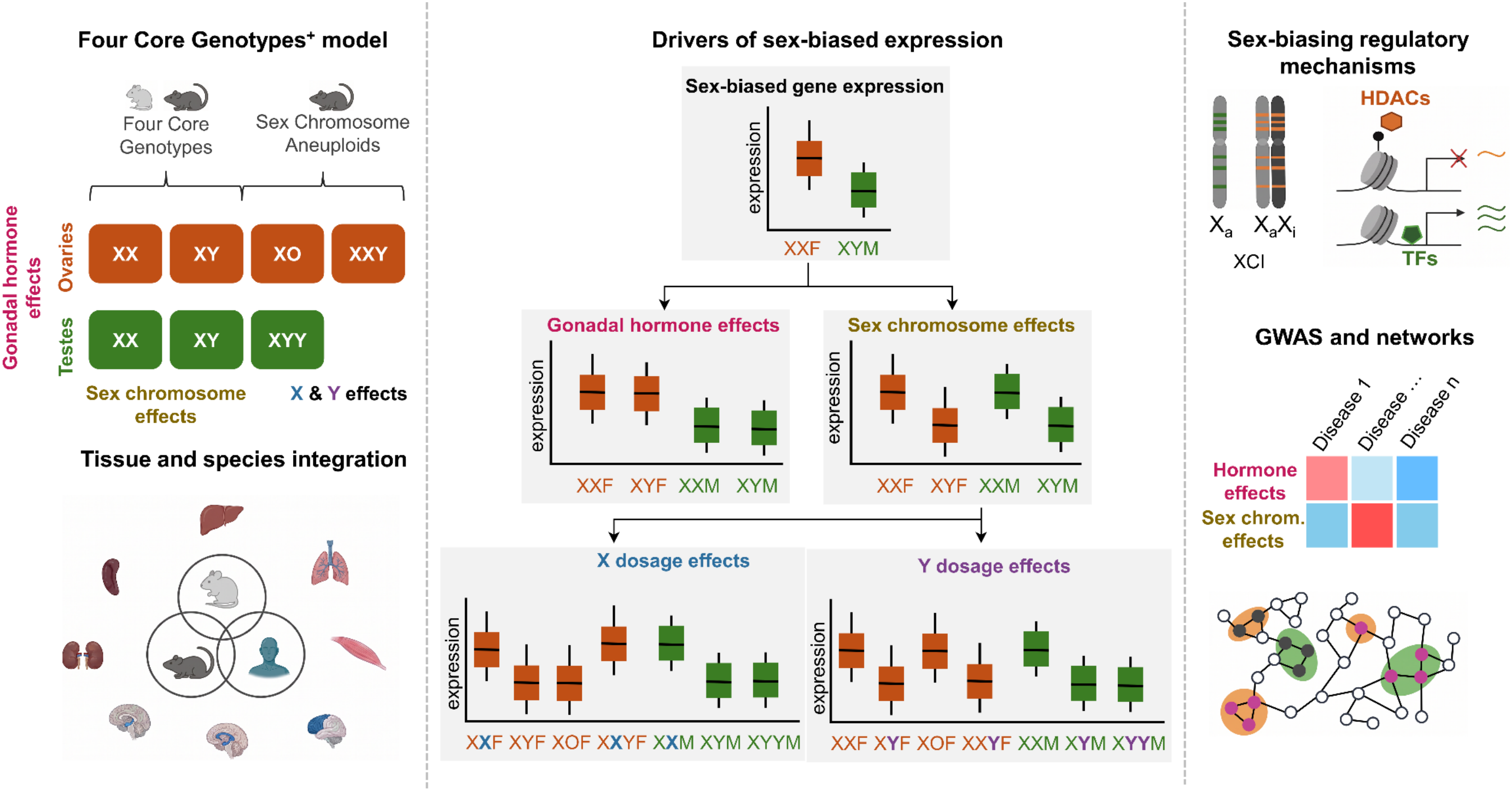

### The magnitude of hormone and sex chromosome effects differs between tissues

For each rat tissue, we first identified sex-biased gene expression using only wildtype males and females (XXF, XYM) (“sex effect”) in a comparison in which all sex-biasing factors are operating. We then interrogated these sex-biased genes for gonadal hormone effects (GHE) and sex chromosome effects (SCE) by applying only the “four core genotypes” component of the rat model (genotypes XXF, XYF, XXM, and XYM). In each tissue, SCE genes were then probed for X and Y dosage effects by applying the “sex chromosome aneuploidy” component of the model (genotypes XOF, XXYF, and XYYM) (Fig. S2). Individual gene expression profiles can be explored at https://01a27951-5331-a48f-ce29-4acea5238885.share.connect.posit.cloud.

Sex influenced gene expression to differing magnitudes across rat tissues (totaling 4,325 unique sex-biased genes of 22,063 total tested genes), from 0.3% in lung to 56% in muscle (Fig. 1A). Muscle is reported to exhibit exceptionally high sex effects across the transcriptome (3). Between 33% (SN) to 69% (spleen) of sex-biased genes were upregulated in females (Fig. 1A). SCE dominated in the spleen (75% of sex-biased genes), whereas GHE dominated in the kidney (92%) and skeletal muscle (83%) and contributed moderately in the remaining tissues (45-51%) (Fig. 1B/1C). For SCE genes, X dosage effects were strongest in spleen, with 589 of 797 SCE DEGs influenced by the number of X chromosomes (73.8%). In contrast, Y dosage effects were strongest in the SN, with 22 of 31 SCE DEGs influenced by the number of Y chromosomes (67.7%) (Fig. 1C). In muscle, kidney, SN and PFC the sex effect across autosomal genes was more strongly correlated with GHE than SCE, while in spleen it was more strongly correlated with SCE than GHE (Fig. 1C; Steiger’s test for dependent correlations, FDR < 0.05; Table S3). Y dosage spanned absence and presence (zero to two copies) whereas X dosage did not (one to two copies), thus, dosage effects could depend on whether a Y chromosome was present or absent. X dosage effects estimated only in rats with a Y (XY, XXY, XYY) closely matched those estimated in all rats (r ≥ 0.97), except in spleen (r = 0.20); in spleen, adding an X also had a smaller effect with a Y (XY vs XXY; slope 0.38) than without (XO vs XX; slope 1.08), suggesting that X dosage effects depend on Y presence. Y dosage effects were consistent in direction but smaller for one vs two Y copies than for Y presence, indicating that Y-dependent expression changes are driven mainly by the presence of a Y chromosome (Fig. S16).

**Fig. 1.**
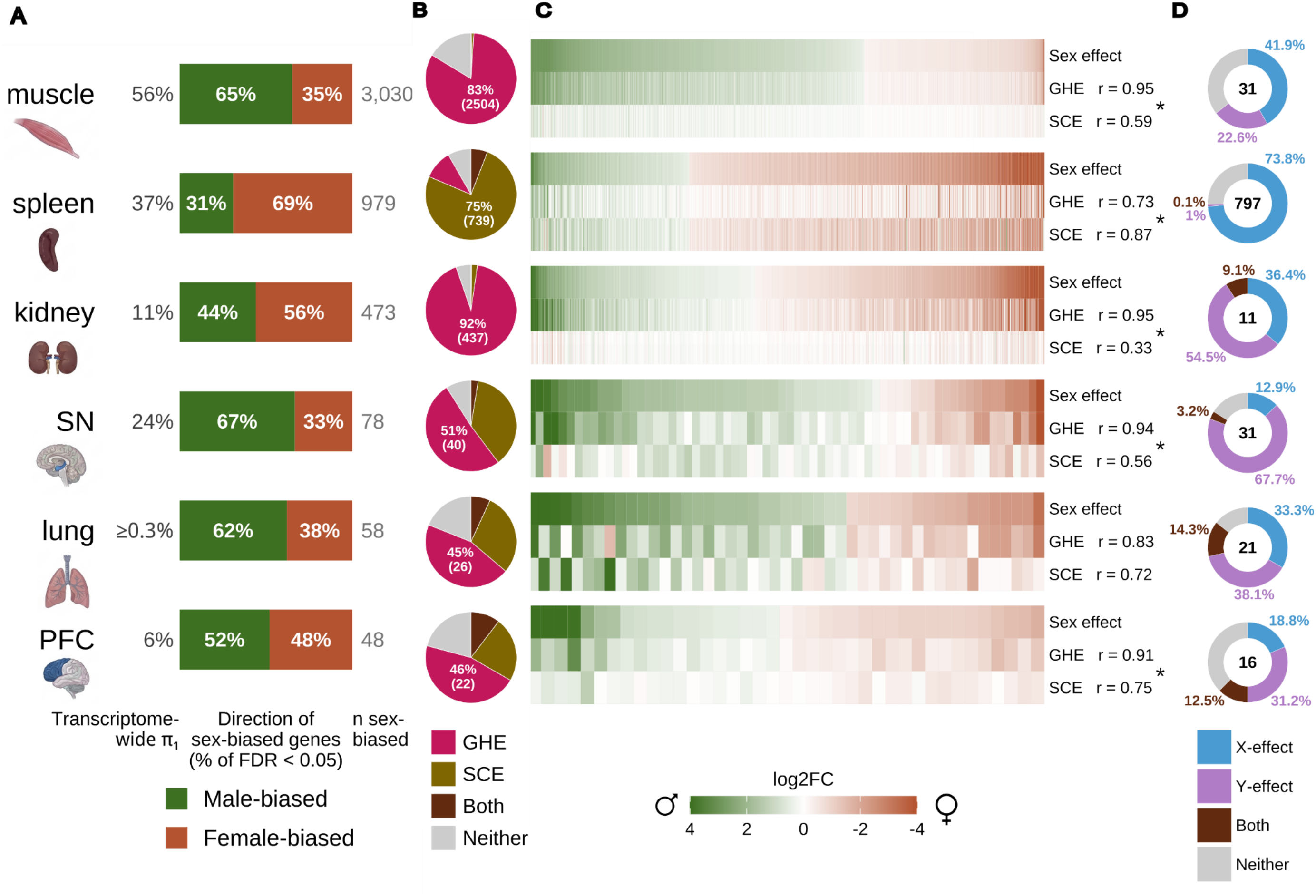
Hormones and sex chromosomes drive sex-biased gene expression to differing degrees across tissues. (**A)** Differentially expressed genes (DEGs) between wildtype (WT) XX females and XY males across six rat tissues (‘sex-biased’ DEGs). Left: transcriptome-wide π₁, the estimated percentage of expressed genes affected by sex (see Methods). Right: the number of sex-biased genes (FDR < 0.05). (**B**) Of the sex-biased DEGs in (A), the proportion which are differentially expressed between rats with the same sex chromosome complement but differing gonad type is termed gonadal hormone effect (GHE; in pink); the proportion of the sex-biased DEGs which are differentially expressed between rats with the same gonad type but different sex chromosome complement is termed sex chromosome effect (SCE; in tan). Sex-biased DEGs which show both GHE and SCE are indicated in dark brown and those which show neither GHE nor SCE are indicated in gray. The largest proportion is labeled with the percentage and, in parentheses, the number of DEGs for the given effect. Each pie chart corresponds to the adjacent tissue in (A). Full results in Table S1. (**C**) Heatmaps of effect sizes (log_2_FC) of autosomal sex-biased DEGs for the sex effect in (A) and GHE and SCE in (B), regardless of their significance in the GHE and SCE comparisons. Columns are the autosomal sex-biased DEGs in each tissue, ordered from most male-biased (left) to most female-biased (right); orange indicates higher expression in females (sex effect: WT XX females; GHE: ovaries; SCE: XX), and green indicates higher expression in males (WT XY males; testes; XY). Pearson correlations (r) between the sex effect and the GHE or the SCE across these genes are on the right. An asterisk denotes a difference between GHE and SCE correlations with the sex effect (Steiger’s test for dependent correlations, BH FDR < 0.05). Heatmaps of effect sizes (log_2_FC) for all genes, including sex-linked genes are in Fig. S11; full statistics are in Table S3. (**D**) Of the SCE DEGs in (B), the proportion of those which are differentially expressed in rats due to X chromosome dosage is termed X-effect (in blue); the proportion of the SCE DEGs which are differentially expressed between rats due to Y chromosome dosage is termed Y-effect (in purple). SCE DEGs which show both an X- and Y-effect are indicated in brown and those which show neither X- nor Y-effects are indicated in gray. The total number of SCE DEGs is in the middle of the donut, with the percentages of X-, Y-, and both effects indicated on the periphery.

### Gonadal hormone- and sex chromosome-driven gene expression is largely tissue-specific

Previous human studies identified tissue-specific sex-biased gene expression (3, 5, 6), suggesting tissue-dependent regulation. Our analysis of the *Sry*-modified rat model confirmed that this sex-biased regulation is largely tissue-specific, with differing relative contributions of GHE, SCE, X dosage effect, and Y dosage effect per tissue (Fig. 2B). Cross tissue comparison identified only one gene, *Rpl17*, encoding ribosomal subunit protein L17 on chromosome 18, consistently higher in gonadal females in all tissues (Fig. 2B/C). In zebra finches, RPL17 protein is sex-biased, colocalizes with androgen receptor, and is hypothesized to play a hormone-sensitive role in sex-biased phenotypes, suggesting hormonal regulation of RPL17 (14). Seven genes were SCE driven in all tissues, encompassing two X chromosome genes (*Xist* and *Eif2s3*) and five Y chromosome genes (Fig. 2B; *Uty*, *Ddx3y*, *Eif2s3y*, *Kdm5d*, *LOC103694537* (Y-linked rat paralog of human X-linked *MED14*)).

**Fig. 2.**
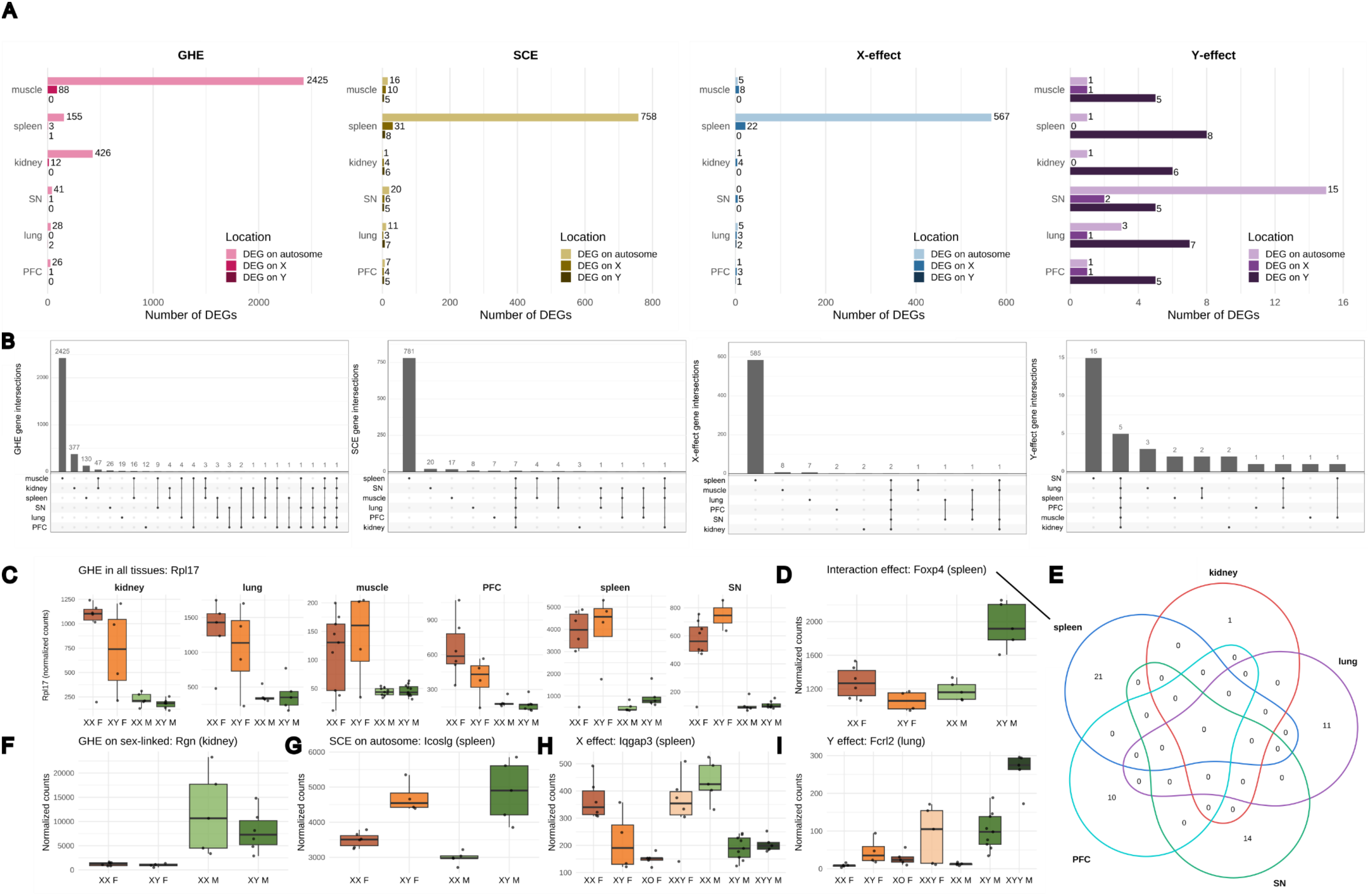
Tissue-dependent sex chromosomal regulation of autosomal gene expression and hormonal regulation of sex chromosome gene expression. (A) Genomic locations of differentially expressed genes (DEGs) across each rat tissue that are driven by gonadal hormones, sex chromosomes, X dosage, and Y dosage (left to right). (B) DEGs shared and specific to each tissue across the four effects corresponding above in (A). (C) Gene expression of the one gene driven by gonadal hormone effect in all tissues, *Rpl17*. (D) Example of GHE x SCE interaction effect in spleen of *Foxp4*. (E) Gene expression driven by the interaction of GHE x SCE in each tissue. (F) Example of gonadal hormone effect on sex-linked gene in kidney, *Rgn* (G) Example of sex chromosome effect on autosomal gene in spleen, *Icoslg.* (H) Example of X dosage effect on autosomal gene *Iqgap3*in spleen. (I) Example of Y dosage effect on autosomal gene *Fclr2* in lung.

To determine whether the effects of gonad type on sex-biased gene expression depended on sex chromosome complement, we fitted a linear model including both factors and their interaction. All interaction DEGs were tissue-specific, and muscle showed no interaction genes despite its large number of GHE DEGs (Fig. 2E). For example, in spleen, Forkhead Box P4 (*Foxp4*), which encodes a FOX family transcription factor, showed higher expression in XYM compared to XXM, yet lower expression in XYF compared to XXF (FDR = 0.02) (Fig. 2D). This suggests that the effect of sex chromosome complement on *Foxp4* expression depends on gonadal phenotype (and vice versa).

### Sex chromosomes regulate autosomal gene expression and hormones regulate sex chromosome-linked gene expression

Genes driven by SCE were mostly autosomal, as expected from the much greater size of the autosomal genome, although X-linked sex-biased genes were strongly enriched for SCE (9–100% of X-linked vs 0.2–81% of autosomal sex-biased genes across tissues; common odds ratio (OR) = 17.2, 95% confidence interval (CI) 8.5–34.8, Cochran–Mantel–Haenszel (CMH) test p < 0.001). Spleen showed an exceptionally high number of autosomal SCE genes (Fig. 2A, second panel). X dosage effects were most robust in the spleen and Y dosage effects in the SN (Fig. 2A, third and fourth panels). Gonadal hormones likewise mostly regulated autosomal genes, with X-linked sex-biased genes less often hormone-driven than autosomal ones (0–79% vs 17–95%; common OR = 0.52, 95% CI 0.36–0.76, CMH p < 0.001) (Fig. 2A, first panel). Eighty-eight of 2,513 (3.5%) and 12 of 438 (2.7%) GHE DEGs in muscle and kidney, respectively, were X-linked, exemplifying gonadal hormone regulation of sex-linked genes (Fig. S17). One example is X-linked *Rgn*, a calcium binding protein, which was higher in kidneys of rats with testes and has an androgen receptor response element (ARE) in its promoter (Fig. 2F; Table S7). SCE, X-chromosome dosage effects, and Y-chromosome dosage effects on autosomal gene expression are exemplified by three genes. In the spleen, *Icoslg*, which encodes an immune co-stimulatory ligand involved in T-cell regulation, was more highly expressed in XY than XX rats (Fig. 2G), while *Iqgap3*, which encodes a signaling scaffold protein involved in cell proliferation and cytoskeletal organization, showed higher expression in rats with two X chromosomes relative to one (Fig. 2H), regardless of their gonad type. In spleen, a second X had a larger effect in rats without a Y (XO vs XX) than in rats with a Y (XY vs XXY), suggesting that X dosage effects in spleen are reduced by the presence of a Y chromosome (Fig. S16). In lung, *Fcrl2*, which encodes an Fc receptor-like protein associated with B-cell function, showed higher expression with increasing Y-chromosome dosage (Fig. 2I). *Fcrl2* additionally showed a Y dosage effect in PFC and SN in the same direction as in lung (Table S1). Y chromosome effects on gene expression were driven by the presence of a Y, with an additional copy affecting few genes (Fig. S16). The GHE on sex-linked genes suggests that the promoters and enhancers of these genes may contain hormone-responsive regulatory elements. The SCE on autosomal genes prompts further investigation into which sex-linked epigenetic regulators, such as transcription factors and histone demethylases, target autosomal regions (15).

### Hormone receptor expression is associated with GHE genes

Sex hormones regulate cell function through hormone receptor (HR) genomic and non-genomic signaling (16). In genomic signaling, hormone-activated receptors act as transcription factors, binding to specific DNA motifs to regulate target gene expression. To understand whether the hormone receptors of gonadal hormones progesterone (progesterone receptor – *Pgr*), androgens (androgen receptor – *Ar*), and estrogens (estrogen receptor alpha and beta – *Esr1* and *Esr2*) contribute to the hormonal regulation of sex-biased gene expression, we checked whether i) they were differentially expressed themselves, ii) they were correlated with GHE DEGs, and iii) the promoters of GHE DEGs were enriched for these receptors’ binding motifs. We tested whether HR expression was associated with the expression of GHE DEGs in each genotype and tissue, which captures the variation in expression (Methods S6). *Esr2* expression levels were associated with GHE DEGs’ expression levels in SN and *Pgr* expression levels were associated with GHE DEGs’ expression levels in kidney and SN (Fig. 3A/C; Fig. S7C), despite the receptor genes’ expression not being sex-biased themselves (Fig. 3B; Fig. S7B). The gene most strongly correlated with *Esr2* in SN was the immediate early gene *Egr2*, responding transiently and rapidly to cellular stimuli (Fig. 3C) (full results in Table S10). GHE DEG promoters were not enriched for motifs of these hormone receptors (Fig. 4A), suggesting that gonadal hormones may regulate these genes through mechanisms other than direct receptor binding at proximal promoters. Altogether, tissues differ in both their hormone receptor expression and their hormone-responsive genes. Thus, differences in receptor expression levels do not seem to underlie the gonadal hormone sex effect on tissues. Rather, GHE sex differences are likely attributed to the testes and ovaries secreting differing levels of hormones.

**Fig. 3.**
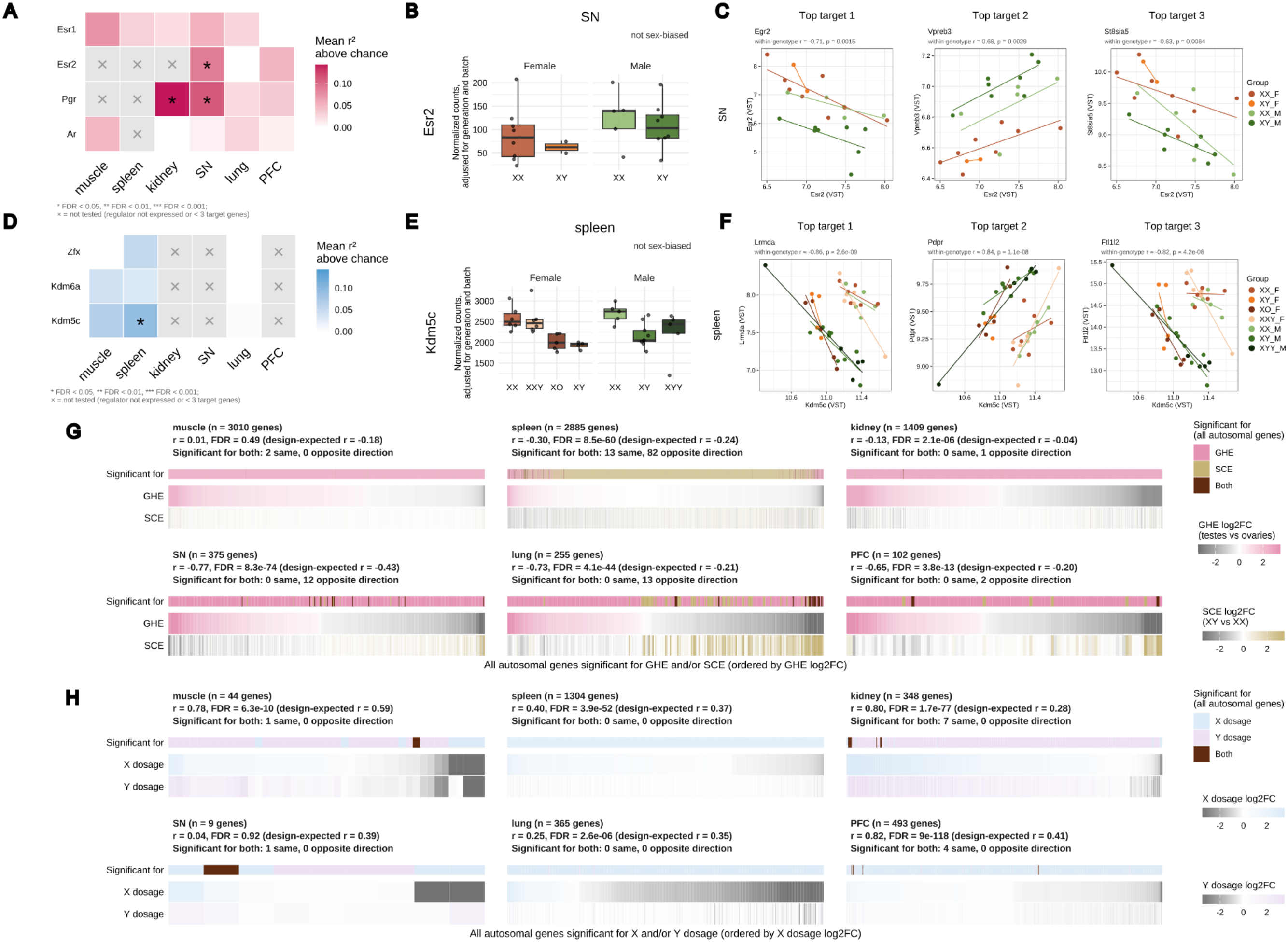
Hormone receptor genes and sex-linked transcription factors and chromatin modifiers in rat tissues. **(A)** Correlation between sex hormone receptor’s (*Esr1*, *Esr2, Ar*, *Pgr*) gene expression (residuals from linear model) and GHE DEGs gene expression (residuals from linear model) across FCG rats in all tissues. **(B)** *Esr2* expression across the FCG rats in SN, significant for correlation in (A). **(C)** Correlation of *Esr2* shown in (A), with gene expression (variance-stabilized adjusted for generation and batch) of the top three correlated GHE DEGs, labeled by genotype. R and p-values are within-genotype (partial) correlations, calculated after removing genotype group and generation/batch. **(D)** Correlation between i) X-linked histone modifiers (*Kdm6a*, *Kdm5c*), ii) X-linked transcription factor (*Zfx*) gene expression (residuals from linear model) and autosomal X dosage effect DEGs gene expression (residuals from linear model) in SN of the Four Cour Genotype (FCG) + sex chromosome aneuploid (SCA) rats. **(E)** *Kdm5c* expression across the FCG + SCA rats in spleen, significant for correlation in (D). **(F)** Correlation of *Kdm5c* shown in (D), with gene expression of the top three correlated X dosage DEGs, labeled by genotype. Kidney had fewer than three autosomal SCE DEGs and thus could not be estimated. **(G)** Regardless of sex bias, GHE and SCE (log_2_FC) of all autosomal genes significant for GHE and SCE (FDR < 0.05) in each tissue, ordered by GHE; r, Pearson correlation between GHE and SCE; design-expected r, the correlation expected from the study design alone. **(H)** Regardless of sex bias, X and Y dosage effects (log_2_FC per additional X or Y chromosome, respectively) of all autosomal genes significant for X and/or Y dosage (FDR < 0.05) in each tissue, ordered by X dosage effect; r, Pearson correlation between X and Y dosage effects; design-expected r, the correlation expected from the study design alone, because X and Y copy number are not independent across genotypes.

**Fig. 4.**
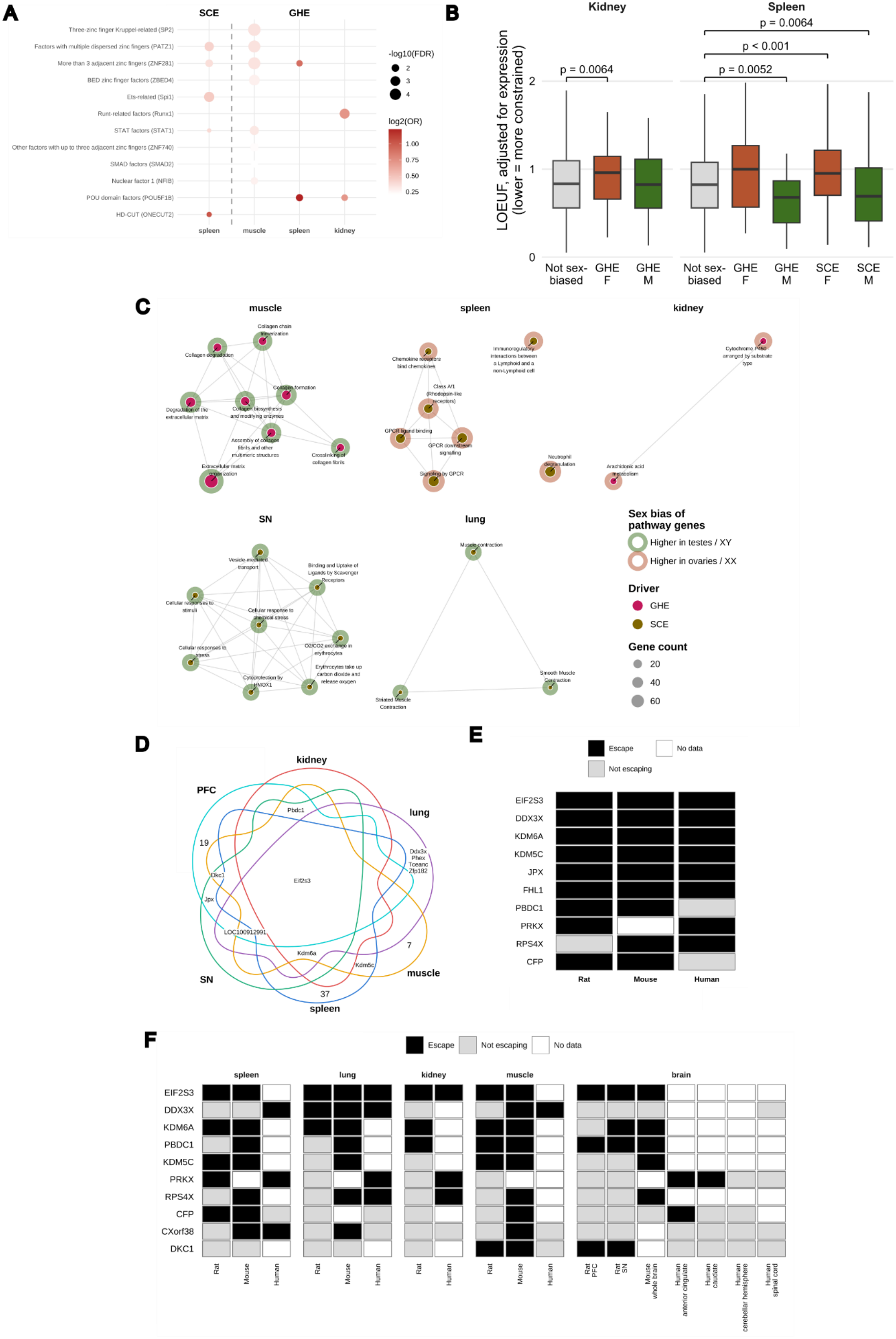
Transcription factors, pathways, evolutionary gene constraint, and X-chromosome inactivation escape. (**A**) Transcription factor (TF) families enriched among GHE and SCE genes in rat tissues (top five families per tissue per effect; full results in Table S7), with most significant TF of the family in parentheses. (**B**) Loss-of-function Observed/Expected Upper bound Fraction (LOEUF) of male- (green) and female- (orange) biased genes in kidney (GHE) and spleen (SCE and GHE) (Fig. S15). (**C**) Over representation analysis of *Reactome* pathways enriched among GHE and SCE genes per rat tissue (top eight pathways per tissue per effect; full results in Table S8), with node color signifying GHE or SCE and halo color signifying male- or female-bias (chromosomal sex for SCE and gonadal sex for GHE) of the majority of genes. (**D**) X chromosome inactivation (XCI) escapees in rat tissues. (**E**) XCI escapees in rat (current study), mouse (20), and human (21) in any tissue. (**F**) XCI escapees per tissue in rat (current study), mouse (20), and human (22).

### Sex-linked transcriptional and chromatin modifiers associated with sex chromosome effect genes

Sex chromosome dosage can influence autosomal gene expression through the activity of sex-linked transcriptional and chromatin regulators (15, 17, 18). In humans, the dosage-sensitive X-linked transcription factor *Zfx* and histone demethylases *Kdm6a* and *Kdm5c*, together with the Y-linked homologues *Uty* and *Kdm5d*, may contribute to the X and Y dosage effects observed across autosomal genes, respectively. To gain insight into the roles of these transcriptional and chromatin modifiers in regulating autosomal gene expression, we checked whether i) they were differentially expressed themselves ii) they were correlated with X and Y dosage effects DEGs in each genotype, and iii) all autosomal genes, regardless of sex-bias, are similarly modulated by X and Y dosage. *Kdm5c* was associated with expression levels of autosomal X dosage effect DEGs in spleen (Fig. 3D/F), despite not reaching significance between males and females (Fig. 3E). *Kdm5c* expression was correlated with that of other X-linked genes, including *Kdm6a* (r = 0.75), *Usp9x* (r = 0.71), and *Ddx3x* (r = 0.49), and negatively correlated with *Eif2s3* (r = −0.60) (Table S10). Thus, the association of *Kdm5c* with autosomal X dosage effect DEGs may reflect these genes varying together rather than *Kdm5c* alone. Among autosomal X dosage effect DEGs in spleen, the gene most strongly correlated with *Kdm5c* was the ferritin light chain gene *Ftl1l2* (Fig. 3F), involved in iron storage. Thus, differential expression of these X-linked regulators did not explain their association with autosomal SCE gene expression, suggesting that the influence of these regulators on the transcriptome is multifaceted. No Y-linked modifiers were associated with autosomal Y dosage DEGs in any tissue, although there were too few genes to test for most tissues (Fig. S7A).

### Hormone and sex chromosome effects oppose each other, and X and Y dosage effects coincide

Gonadal hormones and sex chromosomes may be antagonizing each other to equalize sex differences, where, for example, testosterone suppresses the immune response while the XY chromosome complement stimulates it (19). Sex differences may also be balanced by the inactive X and Y chromosomes having similar effects on gene expression (15). To test these theories, we analyzed all autosomal genes, regardless of whether they were sex biased, for GHE vs SCE and X vs Y dosage effects (Table S13). For these genes, GHE and SCE (log_2_FC) were negatively correlated in all tissues except muscle (Fig. 3G), suggesting that the sex chromosome complement typical of one sex often acts in opposition (i.e. male value is lower than female for GHE but higher than female for SCE) to the gonadal hormones typical of that sex. Furthermore, across all autosomal genes regardless of sex bias, X and Y dosage effects (log_2_FC) were correlated in all tissues except SN (Fig. 3H), suggesting that X and Y similarly regulate the same genes.

### Diverse and tissue-specific transcription factors target promoters of hormone and sex chromosome driven genes

TFs that are not sex-linked may play a role in sex-biased gene regulation (4). To explore this, we examined both SCE and GHE DEGs’ promoters for known TF motifs (Fig. 4A). SCE DEGs in spleen were enriched for five TF families. GHE DEGs were enriched for 11 TF families in muscle, three in kidney, and two in spleen (Fig. 4A; Table S7). No TF motif enrichment was detected in lung, SN, or PFC. Notably, zinc finger-related TF families were implicated in the regulation of both SCE- and GHE-driven DEGs across tissues.

### Sex-biased pathways differ by tissue and driver

By separating gonadal from chromosomal effects, our design enables identifying sex-biased biological processes. In skeletal muscle and kidney, GHE DEGs (Table S8) were enriched for pathways involved in collagen metabolism and CYP450, respectively (Fig. 4B), confirming the hormonal contribution to the sex bias previously reported in these pathways (3, 23, 24). In contrast, immune signaling pathways in the spleen showed contributions from the sex chromosomes. These findings indicate that sex chromosomes and hormones regulate distinct biological pathways, whose control differs between tissues.

### Evolutionary constraint

Previous findings report that sex-biased genes are under lower evolutionary constraint (thus evolve more quickly) than non-sex-biased genes across mammals (5, 6). We tested whether GHE genes and SCE genes upregulated in either sex were less evolutionarily constrained than non-sex-biased genes in each tissue. Constraint of sex-biased genes against human loss-of-function variation (LOEUF)(25) depended on direction and tissue. Female-biased genes were less constrained than tissue-matched non-sex biased background genes in kidney (GHE) and spleen (SCE), whereas male-biased genes were more constrained (SCE) than tissue-matched background genes in spleen (Fig. 4C). Complementary analysis with mouse dN/dS ratios (non-synonymous/synonymous substitutions) (26) largely confirmed these same findings (Fig. S15).

### X-chromosome inactivation (XCI) escapees are tissue- and species-specific

XCI equalizes X-linked gene dosage between females and males by silencing one X chromosome in females. Thus, genes that escape XCI are expressed constitutively higher in XX than XY cells and are potential agents causing sex differences (27). XCI escape differs between humans and mice (28), individuals (21, 22), and tissues (20, 21), and has not been systematically characterized across rat tissues, excluding in stem cells (29, 30). Here, X-linked genes exhibiting >10% expression differences due to X chromosome dosage were deemed XCI escapees in each tissue (31). *Eif2s3* escaped XCI in all rat tissues, while other well-characterized escapees such as *Kdm6a* and *Ddx3x* exhibited tissue-specificity in escape (Fig. 4D). Most XCI escapees were tissue-specific, and between 0.5 % (kidney) - 6.9 % (spleen) of X-linked genes were deemed escapees across the rat tissues, with 74 (9.7%) X-linked genes escaping in at least one tissue (Table S6). XCI differences likely contribute to within- and between-tissue and species sex differences. We identified six XCI escapees that were shared between all three species, regardless of tissue (Fig. 4E). Lung had two XCI escapees that were shared between all three species, *EIF2S3* and *DDX3X* (Fig. 4F). The rest of the escapees displayed tissue- and species-specificity (Fig. S14, Table S6).

### Sex chromosome and hormone effects are largely species-specific across tissues

To understand whether sex effects, SCE, and GHE are conserved across individual genes and tissues, we used publicly available RNA-seq datasets from the FCG mouse model and the human GTEx database and integrated it with our RNA-seq data from FCG rats. Spleen and lung were available for all three species, with six and five genes, respectively, showing conserved sex-biased expression in the same direction across humans and rodents (Fig. 5A).

**Fig. 5.**
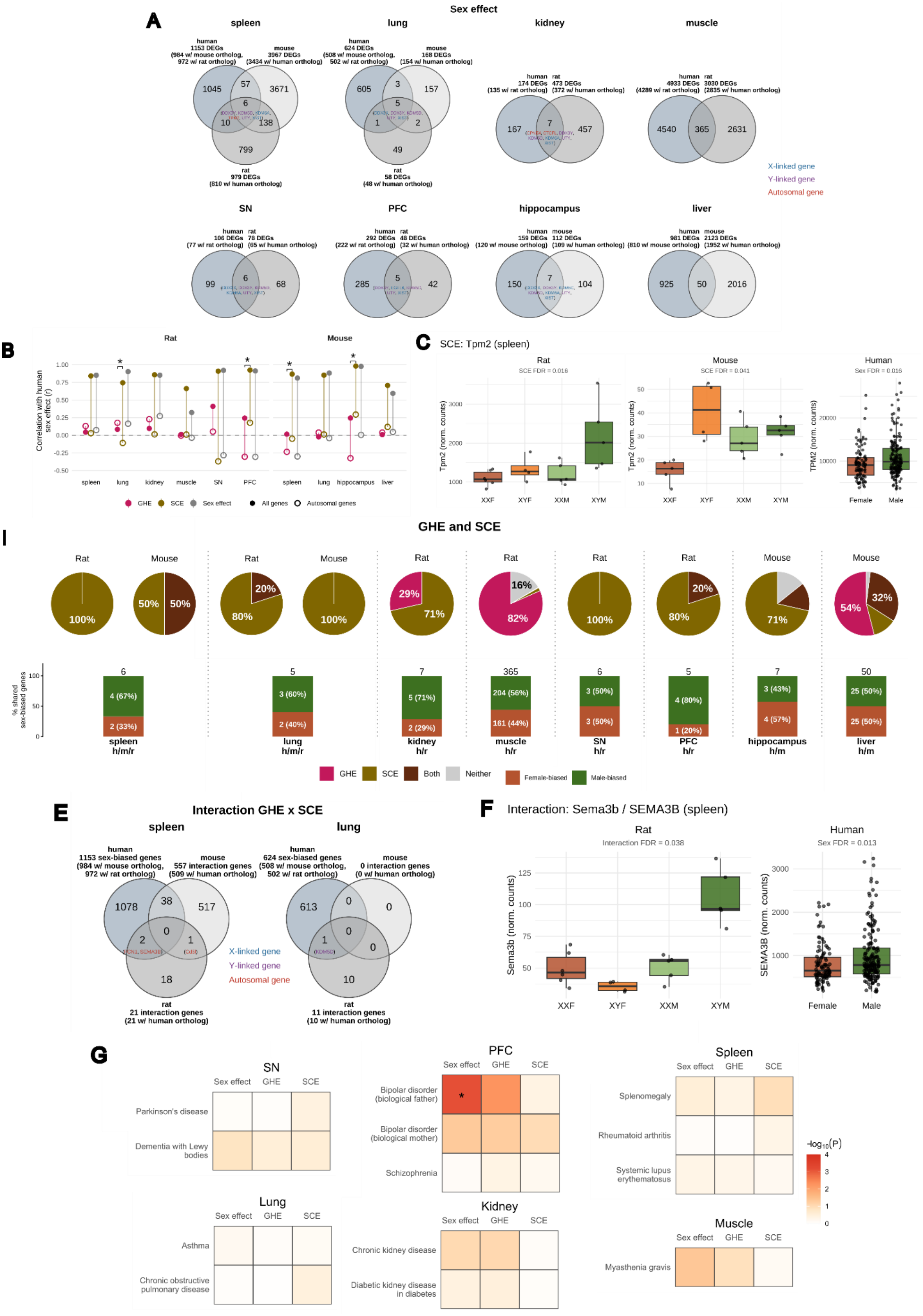
Sex-biased expression and their drivers across mice, rats, and humans. (A) Genes differentially expressed by sex per tissue and species (XX F and XY M rodents only). (B) Pearson correlation between sex difference effect size (log2FC) in humans (from (A)) with SCE and GHE effect sizes (log2FC) in mouse and rats across all human sex-biased genes and autosomal human sex-biased genes that have rodent homologs. Asterisk denotes Steiger test significance (BH FDR < 0.05) between GHE correlation and SCE correlation with human sex-biased genes in each rodent and tissue. (**C**) Example of autosomal sex-biased gene in spleen conserved across humans, rats, and mice, with SCE in mice and rats. (**D**) Genes conserved for sex effect in all species (where data available; from (A)), with pie charts above denoting whether the genes showed a SCE, GHE, both, or neither in rats and mice. (**E**) Human sex-biased genes showing an interaction between SCE and GHE in mice and rats in spleen and lung. (**F**) Example of sex-biased gene conserved between human and rat spleen showing a SCE in rats. (**G**) Enrichment of sex-biased, GHE, and SCE genes in rats for human GWAS risk loci (32) per tissue and relevant disease.

We then investigated whether sex-biased genes in humans were driven by SCE or GHE in rodents, by i) examining effect sizes of human sex-biased DEGs regardless of significance in rodents (Fig. 5B) and ii) overlapping DEGs across the species (Fig. 5D). Correlations between effect sizes at human sex-biased genes were calculated with and without sex-linked genes, since X- and Y-linked genes show large sex effects in all species and could inflate the correlations (Fig. 5B; Steiger test BH FDR < 0.05). Human sex-biased gene expression was more strongly correlated with GHE than SCE in lung (rat), whereas SCE was stronger in PFC (rat), and hippocampus (mouse). In spleen (mouse), GHE showed a stronger negative correlation with human sex-biased expression than SCE, suggesting opposing effects of sex on expression patterns between species. These results might help inform which rodent FCG model is best suited for a given tissue or disease study. Overlapping DEGs (Fig. 5D) comprised mostly sex-linked genes, with one autosomal gene *Tpm2* in the spleen (Fig. 5C), showing higher expression in males across all species, with a SCE in mice and rats (higher in XY rodents of the same gonad type). Across most tissues, excluding liver, muscle, and kidney, human sex-biased genes were SCE driven in rodents as they were mostly sex-linked genes (Fig. 5A/D).

No human sex-biased genes showed conserved GHE × SCE interactions across all three species in lung or spleen (Fig. 5E). One example of a sex-biased gene conserved between rat and human, *SEMA3B* which promotes anti-inflammatory activity, exhibited higher expression in males, with an interaction between sex chromosome complement and gonad type (Fig. 5F; increase in XY males with testes). Sex-biased human genes exhibiting SCE or GHE in rodents suggest certain regulatory mechanisms are conserved across mammals, providing insights into the biological drivers of human sex differences.

### Sex-biased genes in rats are enriched for genetic risk loci for tissue-relevant diseases

Sex differences in genetic architecture (33), liability thresholds (Carter effect) and, perhaps above all, regulation of disease loci contribute to sex differences in disease prevalence, severity, and presentation (1). We investigated whether sex effect, GHE, and SCE DEGs in rats were enriched for known disease-risk loci in diseases relevant to the tested tissue (Fig. 5G). In the PFC, risk loci for bipolar disorder originating from the biological father were enriched among sex effect DEGs, with a non-significant trend towards a stronger association with GHE than with SCE DEGs.

## Discussion

Following the recent characterization of the impact of sex on gene expression across tissues in humans (3), mammalian species (5, 6), and throughout development (5), this study addresses the fundamental unresolved question of what drives sex-biased gene expression in mammals. The relative contributions of gonadal hormones and sex chromosomes to sex-biased gene expression vary across individual tissues (34, 35). Here, we highlighted a major biological contrast between the predominance of GHE in some tissues (e.g., driving > 83% of sex-biased gene expression in skeletal muscle and kidney), and the predominance of SCE in other tissues (e.g., driving > 75% of sex-biased gene expression in the spleen). Robust X dosage effects on autosomal genes in the spleen may be expected given the large number of immune-related genes on the X chromosome (36). Previous studies identified Y chromosome gene expression in non-gonadal tissues, such as *Uty* in the brain (37) and lungs (38), contributing to sex differences. This stark dichotomy between X and Y dosage effects suggests that sex differences across mammalian tissues arise from fundamentally distinct tissue-specific demands. Distinct mechanisms of sex differences may therefore have evolved in response to tissue-specific physiological functions and evolutionary constraints. Skeletal muscle and kidney may be primarily under hormonal regulation because their functions are more dynamic across the reproductive female lifespan (e.g., changes in muscle and kidney function during pregnancy (39, 40) and menopause (41)). Consistent with this, female-biased GHE genes in kidney were more tolerant of loss-of-function variation than other kidney-expressed genes, indicating weaker purifying selection on these genes. This fits with the rapid turnover of sex-biased kidney expression across species (5, 6), the strong, reversible hormonal regulation of kidney gene expression (42, 43), and theory predicting relaxed selection on genes expressed predominately in one sex (44, 45). Additionally, greater strength and associated androgen levels in males (46) may reflect divergent selection on the two sexes, such as for physical competition in males and for maintaining fertility in females (47). In contrast, sex chromosomes may provide a more stable source of regulation across the lifespan, independent of sex hormone actions, which may suit the core functions of immune surveillance and regulation played by the spleen, where sex-biased expression was predominantly under sex chromosome control. Consistent with this, females have stronger immune responses and are more susceptible to autoimmune disease than males, differences that are evident before puberty, persist after menopause (48), and have been linked to X-linked immune genes that escape XCI (49).

Our results further support the species-specificity of sex-biased gene expression (6), with <8% of all human sex-biased genes shared with any rodent in any tissue. Beyond significance thresholds, the sex effects of autosomal human sex-biased genes were not consistently concordant with those of their rodent orthologs (Fig. S12), although the mouse datasets had limitations that may alter sex effects (Methods S1). Autosomal *Tpm2*, which is implicated in the sex bias of COPD (50), was higher in XY animals and individuals, presents an example of conserved drivers of sex bias. The tissue- and species-specificity of sex-biased expression has prompted hypotheses that different sex-driven regulatory mechanisms operate in different contexts (6). Consistent with this, the association between X-linked histone demethylase *Kdm5c* and sex-biased autosomal gene expression was not uniform across tissues, irrespective of whether the regulator itself was differentially expressed. In human cells with varying number of X and Y chromosomes, X and Y dosage alters the expression of autosomal genes, partly via the action of X-Y paralogs such as ZFX/ZFY and KDM6A/UTY (15, 17). Together, sex chromosome effects on autosomal expression are mediated by different regulators in different tissues, and whose regulatory activity does not require sex-biased expression. Other potential mechanisms by which sex chromosomes may regulate autosomal gene expression include differential parental imprint of X-linked genes (51, 52), position-effect-variegation (53), regulation by *Xist* (54, 55), as well as other sex-linked transcription (e.g., sex-linked cofactors)(56) and epigenetic modifiers (e.g., ubiquitinators)(57).

The tissue-specific associations between *Esr2* and *Pgr* expression with GHE gene expression, irrespective of whether the receptor itself was sex-biased, are consistent with GHE arising from differing levels of ovarian and testicular hormones acting on receptors expressed in both sexes. Consistent with a role for these receptors in sex-biased brain gene expression, promoters of female-biased autosomal genes in human cortex are enriched for progesterone and estrogen receptor binding motifs (58), although we did not observe such enrichment among GHE gene promoters in rats. This suggests that these receptors may regulate their targets through distal regulatory elements or downstream signaling cascades (59). Most sex-biased TFs are autosomal, suggesting that their sex bias arises from trans-regulatory effects of sex chromosomes or downstream gonadal hormones (6).

XCI escapees are expressed higher in XX cells, causing sex differences in gene regulation and phenotypes (21, 27). Identifying escapees in a second rodent species further supports the tissue- and species-specificity of XCI escape and provides candidate escapees for future validation via allele-specific analyses. Understanding the consequences of carrying a single copy of an escapee is particularly important for individuals with Turner syndrome (45,X), whose phenotypes are highly variable and for which only one causal gene has been identified to date, *SHOX*, responsible for short stature (60). Identifying the functions of escapees, and their tissue-specificity, may therefore inform the treatment and management of Turner syndrome. Our study did not include humans with sex chromosome aneuploidy, but increasingly available genome-wide data from such individuals (18) could, with appropriate control of variables, provide a sex chromosome aneuploidy model for investigating the drivers of sex differences. However, effects estimated from aneuploid individuals may not fully reflect X and Y dosage effects in euploid individuals, a limitation that also applies to this study. Identifying drivers of sex differences may inform treatment and management of sex-biased conditions. The association of sex-biased expression (stronger GHE) with bipolar risk loci presents avenues for further exploration, as hormone treatments have had some efficacy in bipolar disorder (61).

Sex chromosome and gonadal hormone effects are inseparable in nature, which has made their contributions as drivers of sex differences difficult to disentangle. By separating them experimentally, we show that the answer depends on the tissue and the species. Future studies probing cell type differences and other -omic layers will be valuable in further elucidating the drivers of sex differences. The question is no longer whether sex chromosomes or gonadal hormones drive sex differences, but which aspects of biology each one shapes and how they intersect.

## Acknowledgments

The GTEx data used for the analyses described in this manuscript were obtained from the GTEx Portal on 10/21/2026. Data from the GWAS catalog was accessed on 10/21/2026. Claude Anthropic AI was used for assistance in writing analysis code. Google Gemini Nano Banana was used for assistance in generating the icons and portions of the schematic. We thank Simon Chu for providing valuable feedback on the manuscript.

## Author contributions

Conceptualization: SL^1^, JMR, VRH

Methodology: SL^1^, JMR, SZ

Investigation: SL^1^, JMR, XC, MNG, KVB, NCL, SL^3^

Visualization: SL, JMR, SZ

Funding acquisition: SL^1^, VRH, SL^3^, PW, KMC, DHM, APA, AMG, MRD

Project administration: SL, JMR, VRH

Supervision: SL, JMR, VRH, APA Writing – original draft: SL^1^, SL^3^

Writing – review & editing: SL^1^, JMR, SL^3^, APA, VRH, DHM, KMC, AMG, KVB

## Diversity, equity, ethics, and inclusion

This study addresses sex as a biological variable, which has long been overlooked in biomedical research, contributing to gaps in our understanding of women’s health. All analyses included both sexes in every species studied. Our analyses concern biological sex variables (sex chromosome complement and gonad type) and do not address gender. GTEx donors are predominantly of European ancestry, which may limit how far the human findings generalize to other populations.

## Data and materials availability

Generated raw RNA-seq and phenotype data (rats) have been uploaded to the GEO repository (GSE number to be released with publication) and code is available at https://github.com/shanie-landen/The-origins-of-sex-differences.git. An interactive viewer of gene expression across tissues and genotypes is available at https://01a27951-5331-a48f-ce29-4acea5238885.share.connect.posit.cloud. Mouse data was accessed from GEO: hippocampus GSE184098, liver GSE202977, lung GSE162853, spleen GSE244866. Human data was accessed from GTEx V11.

## Supplementary Materials

Materials and Methods

Figs. S1 to S17

Tables S1 to S13

References (*1–59*)

## Materials and Methods

### S1. Data and Samples

The rat data consist of 256 RNA-seq samples from 73 healthy, gonadally intact rats (13 XX females, 4 XY females, 8 XO females, 8 XXY females, 11 XX males, 24 XY males, 5 XYY males) (“male” and “female” defined by gonad type) (Fig. S1). Briefly, Four Core Genotype (FCG) and sex chromosome aneuploidy (SCA) rats were generated by breeding of two rat lines backcrossed into Charles River Sprague Dawley Crl:CD(SD) strain code 001. All animal procedures were approved by the relevant institutional animal ethics committees. Experiments at Hudson Institute were approved by the Hudson Institute Animal Ethics Committee (approval number MMCB/2022/21) and conducted in accordance with the Australian Code for the Care and Use of Animals for Scientific Purposes. XY rats were created with an autosomal transgene of *Sry*, producing XX and XY progeny with testes. In other rats, CRISPR-Cas9 technology was used to remove Y chromosome factors (including copies of *Sry*) that initiate testis differentiation, producing fertile XY gonadal females. Rat generations/housing and breeding cross for each genotype are outlined in Table S9 and the gene editing, breeding strategies, phenotypic/hormonal measurements, genotyping methods, and transgene insertion details are described in (8). Given that rats have 8-11 *Sry* copies and the strategy to generate the rat model, various rat groups have varying doses of *Sry* that may confound differences caused by sex chromosome complement. Here, we analyzed bulk RNA-sequencing data (specifications in Table S11) from six rat tissues present in the seven sex chromosome genotypes (Table S1) - 42 from kidney, 55 from skeletal muscle, 40 from prefrontal cortex, 41 from substantia nigra, 38 from lung, and 40 from spleen. Despite a lower sample size for XY females (n = 2 - 4), there was sufficient power to detect the effects tested (Fig. S10). RNA was extracted using the AllPrep DNA/RNA Mini Kit (Qiagen, cat. no. 80204) or the AllPrep DNA/RNA/miRNA Universal Kit (Qiagen, cat. no. 80224). RNA integrity numbers (RINs) were assessed with an Agilent 2100 Bioanalyzer (RNA 6000 Nano Kit) or an Agilent 4200 TapeStation (RNA ScreenTape, and generally RINs > 6.0 were used for analysis unless higher RIN could not be achieved. One sample (lung, XX female) was excluded because of low sequencing depth and a low proportion of uniquely mapped fragments. All retained samples had 9.9–68.6 million fragments assigned to genes. In total, 22,132 rat genes were investigated. Throughout this manuscript, we have defined female- and male-biased depending on the type of effect: for GHE, based on ovaries or testes, and for SCE based on XX or XY.

The mouse data consist of 111 RNA-seq samples from FCG mice (25 XX females, 28 XY females, 30 XX males and 28 XY males). The gene editing and breeding strategies used to produce FCG mice are described in detail in (51, 62–64). In FCG mice, there is no wild-type male group as the XY males carry a Y chromosome in which *Sry* has been deleted (Y⁻) together with an autosomal *Sry* transgene, so the XX female vs XY male comparison is between FCG genotypes rather than wild-type animals. Here, we analyzed publicly available data from four mouse tissues (Fig. S1): 23 samples from hippocampus, 24 from liver, 45 from lung and 19 from spleen. In total, 18,919 genes were investigated in the mouse RNA-seq datasets. Mouse data were accessed from GEO: liver GSE202977 (9), spleen GSE244866 (10), lung GSE162853 (11), and hippocampus GSE184098 (12). Of note, the mouse FCG data may be limited in its ability to measure sex differences, especially GHE as the study protocols differed from the study protocol of the rats (intervention and disease modeling in mice). The mouse hippocampus samples were from 12-month aged mice, potentially mitigating GHE. The mouse liver samples were from statin vs chow diet mice both with an Apoe-knockout background, treatment/diet were accounted for in the linear model and as such should not confound the results (Methods S2 and S3). The mouse lung samples were from neonatal mice, potentially mitigating GHE. The mouse spleen samples were from immunized mice, specifically, isolated spleenocytes, potentially influencing the comparability between species.

The human data consist of the GTEx v11 data which has RNA-seq samples from 103 - 803 post-mortem donors, depending on the tissue. The GTEx sample collection, phenotype data, and quality control are described in detail in (13). We removed donors with variations in sex chromosomes. Here, we analyzed eight tissues that were analyzed in the rat and mouse datasets for integration purposes, comprising 103 samples from kidney, 803 from skeletal muscle, 183 from substantia nigra, 268 from prefrontal cortex, 273 from spleen, and 399 from lung.

Rat and mouse sequencing reads were aligned with *Rsubread* to the following genome assemblies: rat GRCr8 (RefSeq GCF_036323735.1; annotation release RS_2024_02) and mouse GRCm39 (RefSeq GCF_000001635.27; annotation release RS_2024_02). Human gene counts were obtained from GTEx v11, in which reads were aligned to GRCh38 with GENCODE v39 annotation. Raw gene-level count matrices were generated from the resulting BAM files using *featureCounts* from *Rsubread*. Raw counts were used as input for all differential expression analyses described below. False discovery rate (FDR) < 0.05 was deemed significant throughout the manuscript. The analysis pipeline for the manuscript is deposited under https://github.com/shanie-landen/The-origins-of-sex-differences.git.

### S2. Identification of sex-biased gene expression

We quantified sex-biased gene expression separately in each tissue and species. For each tissue in rodents, we excluded genes with low expression (<10) and those which were present in less than the number of minimum samples representing a genotype. These parameters were applied for the mouse and rat data. The genes tested and sex-biased genes per tissue are in Table S1 (rats) and Table S2 (mice).

Sex effects were estimated within each tissue using XX females and XY males (excluding rats sequenced in one of nine RNA-seq batches, in which sex was completely confounded with breeding generation/colony). For mouse FCG there is no true XYWT male, rather XY males have the *Sry* transgene and Y chromosome deleted for *Sry* (7). The rat XXF and XYM are true wildtype animals. Models included sex, breeding generation (for rats; gen1 bred in the Hudson Institute, gen2 bred in Medical College of Wisconsin, and gen3 bred at the University of California Los Angeles), and sequencing batch as covariates where they varied within a tissue (for rats: kidney, lung and spleen: batch only or none; muscle, PFC and substantia nigra: generation + batch). In a sensitivity analysis, estimated sex effects were identical (log_2_FC correlation r = 1) whether models used generation 1 animals only, all animals excluding the one confounded batch, or all animals including it. Additionally, the number of DEGs per tissue in the sensitivity analysis was similar across the three models tested. To test for sex effects in rodents, we applied a linear model of the form:

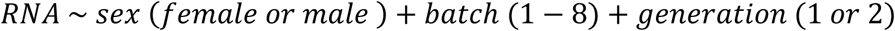

Where batch and generation were only relevant for rat samples. For mouse liver FCG data, the intervention (statin vs chow diet) was also included in the linear model (Methods S1).

The proportion of genes with a sex effect in each tissue was estimated as π₁ = 1 − π₀, where π₀ is the estimated proportion of true null hypotheses, calculated from the distribution of p-values of all tested genes using the *pi0est* function of the *qvalue Rstudio* package (65), with default settings (λ = 0.05–0.95 in steps of 0.05, smoothing-spline estimator). Unlike counts of genes passing a significance threshold, π₁ uses the full p-value distribution and is therefore less dependent on sample size, which differed between tissues. π₁ estimates were interpreted together with the corresponding p-value histograms (Fig. S10), which were inspected to confirm that p-values under the null were approximately uniform.

For human sex-biased expression, gene-level read counts and sample and donor annotations were obtained from GTEx release v11 (GTEx Portal, dbGaP phs000424; RRID: SCR_013042). Counts were indexed by versioned Ensembl gene IDs (GENCODE v47). Ensembl IDs and HGNC gene symbols were mapped with *org.Hs.eg.db* (v3.23.1) *Rstudio* package. Donor sex, age (10-year bins), and Hardy scale cause-of-death classification (DTHHRDY) were matched to samples by donor ID; RNA integrity number (SMRIN) and total ischemic time (SMTSISCH) were taken from the sample annotations. Samples with zero total reads were removed. GTEx tissues for which matching FCG rodent data was available was analyzed (frontal cortex (BA9) for rat prefrontal cortex and kidney-cortex for rat kidney). After quality control and filtering, 2,742 samples were analyzed across the eight tissues: 836 from 297 female donors and 1,906 from 613 male donors (Fig. S1). Reported sex in human samples was checked against raw counts of *XIST* (X inactive specific transcript) and seven Y-linked genes: *RPS4Y1* (ribosomal protein S4 Y-linked 1), *DDX3Y* (DEAD-box helicase 3 Y-linked), *KDM5D* (lysine demethylase 5D), *UTY* (ubiquitously transcribed tetratricopeptide repeat containing, Y-linked), *EIF1AY* (eukaryotic translation initiation factor 1A Y-linked), *ZFY* (zinc finger protein Y-linked) and *USP9Y* (ubiquitin specific peptidase 9 Y-linked). A threshold of 100 reads was used to separate expression from background noise: samples annotated as male with *XIST* > 100 reads, or annotated as female with *RPS4Y1* > 100 reads, were flagged as potentially sex-discordant. Each flagged sample was inspected manually, taking into account the number of Y-linked genes detected and its *XIST* count relative to the mean of annotated males in the same tissue. Based on this inspection, 17 samples annotated as male, all with *XIST* > 150 reads, were excluded before differential expression analysis. No samples annotated as female were excluded. Within each tissue, samples were retained if sex, age, death classification, RIN and ischemic time were all available, and one sample per donor was kept. Genes were analyzed at the Ensembl gene level and retained if they had at least 10 reads in at least 20% of the samples of that tissue, applied after sample exclusion. Sex differences were tested separately in each tissue with *DESeq2* (v1.52.0; RRID: SCR_015687) by applying a linear model of the form:

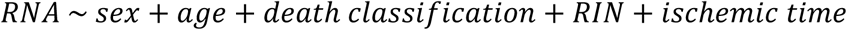

Where age (10-year bins, 20–79 years) and death classification (Hardy scale) were categorical, and RIN and ischemic time were standardized (z-scores) within each tissue. Female was the reference level, thus a positive log_2_FC indicates higher expression in males. Default *DESeq2* settings were used, except that outlier counts were not replaced (*minReplicatesForReplace* = Inf). Genes with a Benjamini–Hochberg adjusted P < 0.05 for the sex coefficient were considered sex-biased. Gene symbols were added after testing by mapping version-stripped Ensembl IDs with *org.Hs.eg.db* (first symbol when several matched).

### S3. Identification of sex chromosome effects (SCE) and gonadal hormone effects (GHE)

Sex differences in RNA expression caused by gonadal hormones were identified from the contrast of gonadal status (testes vs. ovaries) and those caused by sex chromosomes were identified from the contrast of sex chromosome complement (XY vs. XX). This analysis was restricted to XX and XY samples and the previously identified sex-biased (sb) genes. Differentially expressed genes between gonadal males and females as well as XX and XY mice and rats were identified by applying the linear model:

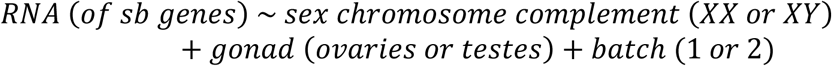

Given that this represents a targeted sub-analysis and to not violate dispersion estimate and multiple testing assumptions, first, *DESeq2* was run on the whole dataset to obtain size factors and moderated dispersion estimates and then the un-adjusted *DESeq2* p-values and shrunken LFCs were extracted for the sb-genes and BH was applied to those p-values. P-values from the sex chromosome complement and gonad coefficients were re-adjusted for multiple testing (BH) across the candidate sex-biased genes only, rather than genome-wide. Batch was included where relevant (Table S9).

Genes driven by the interaction between SCE and GHE in mice and rats were identified by applying the linear model:

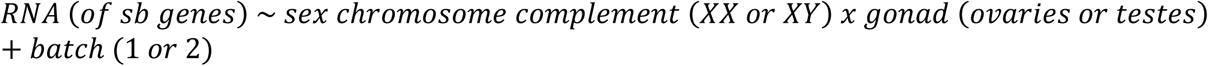

The same multiple testing correction was applied as described above. Batch was included where relevant (Table S9). The proportions of GHE and SCE genes among X-linked and autosomal sex-biased genes were compared in each tissue using two-sided Fisher’s exact tests (Benjamini–Hochberg corrected), and across tissues using an exact Cochran–Mantel–Haenszel test stratified by tissue.

### S4. Identification of X and Y dosage effects

X and Y chromosomes dosage effects were identified from previously identified SCE genes in each tissue separately, using all genotypes. Differentially expressed genes between animals with one or two X chromosomes and zero, one, or two Y chromosomes were identified by applying the linear model:

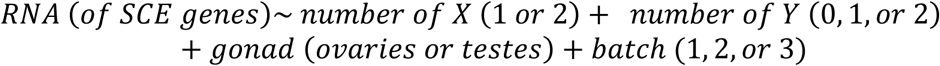

Given that this represents a targeted sub-analysis, the same methodology was used to identify X and Y dosage effects using the SCE genes identified as was used to identify GHE and SCE genes from sb-genes. Specifically, dispersion estimates were performed on all genes, then P-values from the number of X and number of Y coefficients were re-adjusted for multiple testing (BH) across the candidate SCE genes only, rather than genome-wide.

### S5. Effect size comparisons of SCE genes and GHE genes with sex-biased genes

For each sex-biased gene (identified from the XX female vs. XY male wild-type comparison) in a given tissue, we compared its effect size (log_2_FC) from the sex effect analysis to its effect sizes from the GHE and SCE analyses. For each tissue, we calculated the proportion of sex-biased genes for which the GHE or SCE effect size direction matched the sex-effect direction (concordance), as well as the Pearson correlation between the sex-effect size and each factor’s effect size across all sex-biased genes in that tissue. Comparisons were made between rats only (Fig. S11; Fig. 1C; Table S3), mice only (Fig. S13; Table S4), and between human sex-biased genes with both mouse and rat GHE and SCE genes (Fig. S12; Table S5). For human sex-biased genes in each tissue, the human sex effect was correlated with the GHE and SCE effects of their one-to-one rat and mouse orthologs (Pearson, all and autosomal genes), and the GHE and SCE correlations were compared using Steiger’s test (Benjamini–Hochberg corrected).

### S6. Identification of transcriptional regulators associated with X dosage, Y dosage, and GHE genes

To test whether candidate regulators might underlie sex-biased gene expression, we tested whether their expression was associated with that of GHE and SCE DEGs (“target genes”) among rats of the same genotype. When a regulator itself differs between genotypes (e.g., Kdm6a), a correlation across all rats could arise simply because the regulator and the DEGs differ between the same groups; to rule this out for every regulator, we used only variation among rats of the same genotype (group = sex chromosome complement and gonad type; e.g., XYF). The candidate regulators were the hormone receptors *Esr1*, *Esr2*, *Pgr* and *Ar*, the X-linked modifiers *Zfx*, *Kdm6a* and *Kdm5c*, and the Y-linked modifiers *Uty* and *Kdm5d*. Hormone receptors were tested against GHE genes (excluding the receptor itself) in XX and XY rats (FCG model), and X- and Y-linked modifiers against autosomal X dosage and Y dosage genes, respectively, in all genotypes. Each analysis was performed separately in each tissue. Expression was transformed with the *DESeq2* variance-stabilizing transformation (vst, blind = FALSE). For the regulator and for each target gene separately, the transformed expression values were modeled with a linear model of the form:

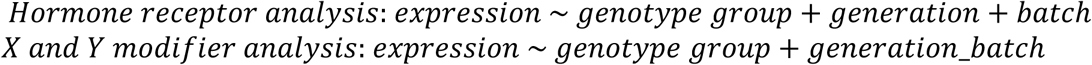

where genotype group is a factor with one level per combination of sex chromosome complement and gonad type (e.g. XYF), and generation, batch, and the combined generation_batch factor were included only if they had more than one level in that tissue (see Methods S3 for more information on batch and generation consideration in linear models). For each rat, the residual of this model (observed expression minus the expression predicted from its genotype group and generation/batch) was obtained, giving, for the regulator and for each target gene, one residual value per rat. Residuals were used for both the regulator and the target genes, so that each correlation compared how far a rat sat above or below its genotype group and batch average for the regulator with how far it did for the target gene.

For each target gene, the Pearson correlation coefficient (r) was then calculated between the regulator’s residuals and that target gene’s residuals across all rats in the tissue. Because genotype group and generation/batch had been removed from both, this is the partial correlation between the regulator and the target gene, controlling for genotype group and generation/batch. The association statistic was the mean of the squared correlation coefficients (mean r²) across all target genes, so that positive and negative correlations contributed equally.

Significance was assessed by permutation. The regulator’s transformed expression values were randomly shuffled among rats sharing the same genotype group and generation/batch; the same linear model was fitted to the shuffled values to obtain new regulator residuals; and the Pearson correlations with the (unchanged) target gene residuals and their mean r² were recalculated. This was repeated 10,000 times, and the p-value was calculated as (number of permuted mean r² values ≥ the observed mean r² + 1)/(10,000 + 1). P-values were adjusted with the Benjamini–Hochberg method across all regulator and tissue combinations tested. DEG sets with fewer than three target genes, or in which the regulator was not expressed in that tissue, were not tested. Results were unchanged when expression was log_2_(normalized count + 1) transformed instead of variance-stabilized.

### S8. Transcription factor binding site (TFBS) motif enrichment analysis

Promoters (−1,000 to +100 bp around the TSS; rat RefSeq GRCr8) were scanned for JASPAR 2026 CORE vertebrate motifs ([1,019] matrices) with *motifmatchr*. For each tissue, motif frequency in promoters of SCE or GHE genes was compared with all other genes tested in that tissue (Fisher’s exact test; Benjamini–Hochberg FDR < 0.05, within tissue and gene set). Significant enrichments (odds ratio > 1) were summarized by JASPAR TF family, retaining the most significant motif per family. Full results are in Table S7.

### S9. Species-specificity of sex-biased expression and their drivers

We intersected the lists of sex effect, SCE, GHE DEGs identified independently in rat, mouse, and human datasets for a given tissue. The chromosomal location of genes in the resulting intersection was cross-referenced against each species’ differential expression results.

### S10. X chromosome inactivation escape across tissues and species

Candidate genes that escape XCI in rats were identified by testing for X dosage, while controlling for Y dosage and gonad type, among all expressed X-linked genes in each tissue, using the linear model of the form:

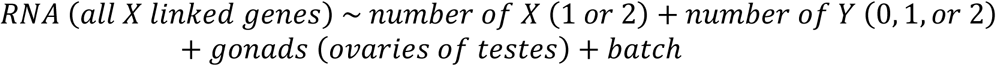

We additionally required candidate escapee genes to exceed a minimum effect size of 0.1375 log_2_FC (10%) (31, 66) per the additional X chromosome. *Xist* was excluded. We compared our candidate escapee gene set against previously reported consensus XCI escapee genes in mice and humans. Lists of escapees were obtained from previous studies (Table S6). For tissue-specific human escape (allele-specific expression in three females with non-mosaic XCI) (22), we followed the authors’ criterion, a gene escaped in a tissue when allelic expression was ≤ 0.4 (≥ 10% of expression from the inactive X) in all females with data, and was classified as variable when females disagreed. General human escape was obtained from (21). Tissue-specific and general mouse escape was obtained from (20), which performed allele-specific expression in adult tissues (liver, whole brain, heart, skeletal muscle, lung, thymus, spleen), with biallelic expression indicating escape. In mice, a gene was classified as escaping in general if it escaped in at least one tissue.

Genes were matched across species by their human ortholog symbol using rat–human and mouse–human ortholog tables; rodent orthologs not located on the X chromosome were classified as not X-linked. Spleen, lung, and muscle were compared across all three species, kidney between rat and human (kidney cortex), and brain using rat SN and PFC, mouse whole brain, and the human brain regions available. Missing data reflect untested genes in rat (expression filter), the absence of informative heterozygous SNPs or of sampled tissue in human, and uninformative or unreported genes in mouse, as only genes escaping in at least one tissue were reported. Genes were ranked by the number of tissues in which they escaped in all three species, then in at least two species. Enrichment of rat escapees among human escape genes was assessed per tissue by Fisher’s exact test against all X-linked genes tested in that tissue, with Benjamini–Hochberg correction across tissues.

Missing data reflect species-specific limitations. In rat, genes not passing the expression filter in a tissue were not tested; rat orthologs not located on the X chromosome are shown separately as not X-linked. In human, data were absent when no informative heterozygous SNP was available in any of the three females, expression was too low for allele-specific measurement, or the tissue was not sampled (no SN or PFC; spleen and muscle from a single female). In mouse, data were absent when the tissue was not profiled (adult kidney), the gene was not informative in a tissue, or the gene was not reported by Andergassen *et al*., whose list includes only genes escaping in at least one tissue; mouse genes shown as no data may therefore be subject to XCI.

### S11. Ortholog identification across species

Orthologs between rat, mouse and human were obtained from NCBI Gene (downloaded October 13, 2026) and the Mouse Genome Informatics (MGI) vertebrate homology report (October 13, 2026). NCBI ortholog calls are largely one-to-one. MGI homology classes, which also capture many-to-many relationships within gene families, were added for genes not covered by NCBI, contributing human orthologs for 2,357 rat and 3,347 mouse genes. Rat/mouse orthologs were taken primarily from MGI. Genes still lacking an ortholog in one species pair were linked through the third species where both links existed, or by an identical gene symbol when both genes lacked a partner, the match was one-to-one, and gene type and chromosomal location (X, Y or autosomal) agreed. Sex-chromosome genes lacking orthologs were reviewed manually, and *Xist*, *Zfy*, *Tspy1* and all rat *Sry* copies were added. For cross-species comparisons, genes were grouped into ortholog groups; most groups were one-to-one (median 2 genes), with a small number of larger groups corresponding to multi-copy gene families. A small number of large ortholog groups (≤67 genes) corresponded to lineage-expanded multi-copy families (e.g., KRAB zinc-finger, vomeronasal and olfactory receptor, protocadherin-γ and interferon-α clusters); shared sex bias within such groups was interpreted at the family level.

### S12. Over-representation analysis of pathways

Over-representation analysis was performed using Reactome (*ReactomePA*, *enrichPathway*) for GHE and SCE gene sets in each tissue. Gene symbols were mapped to Entrez identifiers using the NCBI RefSeq annotation file for the rat GRCr8 genome assembly (GCF_036323735.1). For each tissue and effect type, the corresponding gene set (if it contained at least three mapped genes) was tested for pathway over-representation against a background of all genes that passed filtering in the wild-type sex comparison for that tissue. P-values were adjusted using the Benjamini–Hochberg method, and pathways with an adjusted p-value (FDR) < 0.05, and at least two genes were considered significant.

### S13. Sensitivity analyses

We performed four sensitivity analyses to assess the robustness of X and Y dosage effects with the rat SCA. Each model was fitted in *DESeq2* with the same covariates as the main model (generation/batch and, where applicable, gonad type), dropping any covariate levels absent from a subset. First, although gonad type was included as a covariate in the main model, we tested whether X and Y dosage effects were consistent across hormonal environments, rather than being driven by one gonad type and potentially masked when animals were analyzed together. To do this, we refitted the model separately in animals with ovaries (XO, XX, XY and XXY) and animals with testes (XX, XY and XYY), removing the gonad term. Second, in the main model X dosage ranged from one to two copies, whereas Y dosage ranged from zero to two copies, so the Y effect combined the presence of a Y chromosome (zero vs one copy) with an additional copy (one vs two copies). To compare X and Y dosage on the same basis, we refitted the model after excluding animals without a Y chromosome (XO and XX), so that both X and Y dosage compared one versus two copies. For both analyses, we compared the effect sizes (log_2_FC) of the original X and Y dosage DEGs with those from the sensitivity models, using Pearson correlation and the proportion of genes with the same direction of effect. Third, to test the assumption of a linear (per-copy) dosage effect, we refitted the main model with X and Y dosage coded as factors rather than numeric variables. In other words, some comparisons (e.g. XY vs. XYY) may not reflect Y dosage effects in the comparison of typical XXF vs. XYM since adding a second Y chromosome may have different effects compared to adding a Y while removing an X. Y dosage effects were assessed as one versus zero copies (Y presence) and two versus one copies (additional Y), and the overall Y effect was tested with a likelihood ratio test against a model without Y dosage. FDR was calculated within the SCE gene set, as in the main analysis, and we compared the number of DEGs and effect sizes between numeric and factor coding. Fourth, we refitted the model with genotype group as a single factor (one level per genotype, with the same covariates) and estimated the effect of adding a single sex chromosome between specific genotypes. Using XO animals as a common starting point (4A), adding an X (XO vs XX) or a Y (XO vs XY) changes only one chromosome, so that X and Y effects can be compared directly with each other; we also tested whether the effect of adding a sex chromosome depends on whether it produces a disomy or a trisomy (4B) (for X, XO vs XX and XY vs XXY; for Y, XO vs XY, XX vs XXY and XY vs XYY (a second Y, in animals with testes)). For each comparison, we fitted a linear regression of the log_2_FC of the original X or Y dosage DEGs on their per-copy log_2_FC from the main model, and report the slope (a slope of one means the step reproduces the per-copy effect) and the Pearson correlation. All results in Fig. S16. X and Y dosage effects were largely robust across the sensitivity analyses. When the model was fitted within each gonad type (sensitivity analysis 1), 99.5–100% of X DEGs showed the same direction of effect across tissues in ovaries and 70–100% in testes, and 85.7–100% of Y effect DEGs did so. When animals without a Y chromosome were excluded (sensitivity analysis 2), 100% of X effect DEGs showed the same direction of effect in all tissues except spleen, where only 22.8% did. Y effect DEGs also remained consistent in direction (85.7–100%), but their effects were smaller when estimated from one versus two Y copies (sensitivity analyses 1B and 2) than from Y presence. When dosage was coded as a factor (sensitivity analysis 3), most Y effect DEGs were also identified (56 of 63 across tissues), with few genes responding to an additional Y copy. Adding a first Y reproduced the per-copy Y effect whether it produced a disomy or a trisomy (XO vs XY slopes 1.14–1.36; XX vs XXY 1.11–1.22), whereas a second Y had little effect (XY vs XYY 0.13–0.17; sensitivity analysis 4), confirming that Y dosage effects mainly reflect Y presence. In spleen, adding an X had a smaller effect when a Y was present (XY vs XXY slope 0.38) than when it was absent (XO vs XX slope 1.08), consistent with sensitivity analysis 2.

### S14. Evolutionary constraint of sex-biased genes

For each tissue, GHE, SCE, and GHE & SCE genes were divided by direction of bias using log_2_FC (testes vs ovaries for GHE; XY vs XX for SCE). The background for each tissue comprised all genes passing expression filtering in that tissue that were not among the sex-biased genes tested. Rat genes were mapped to one-to-one human orthologs using the orthologs as described above. Gene-level constraint was taken as the LOEUF score (upper bound of the observed/expected loss-of-function ratio) from gnomAD v4.1.2, using the MANE Select transcript of each gene and matching on human Ensembl gene ID. The main figure analysis was restricted to autosomal genes (defined by the human ortholog’s chromosome); analyses including X-linked genes are shown in the supplement. Within each tissue, each GHE, SCE or GHE&SCE group with at least 10 genes was compared with the tissue background using a linear model of the form:

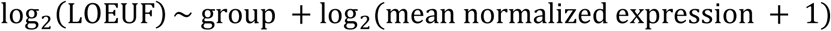

Differences in LOEUF without adjustment for expression were also tested with Wilcoxon rank-sum tests. P-values were adjusted across tissues using the Benjamini–Hochberg method.

### S15. Rodent protein evolution (dN/dS)

One-to-one rat–mouse orthologs were obtained as described above and restricted to strict one-to-one pairs (18,184). NCBI Gene IDs were linked to Ensembl release 116 genes (rat GRCr8, mouse GRCm39) through NCBI Gene cross-references, and coding and protein sequences were obtained from Ensembl; where Ensembl Compara also identified the pair as one-to-one orthologs, the proteins used by Compara were analysed, and otherwise the longest protein of each gene. Pairwise dN, dS and dN/dS were estimated with yn00 from PAML v4.10.10 (67), yielding estimates for 16,709 of the 16,792one-to-one protein-coding ortholog pairs. Estimates with dS < 0.01 or dS > 2 were excluded. Rat genes in the expression data were matched to ortholog pairs by gene symbol, and the tissue analysis was performed as for LOEUF, using log2(dN/dS + 0.01) as the outcome (to accommodate genes with dN/dS = 0) and defining autosomal genes by rat chromosome.

### S16. GWAS enrichment

For each rat tissue, we selected 1-3 relevant conditions with robust sample sizes from the GWAS Catalog. We selected 13 conditions (Table S12). GWAS files were provided on either GRCh37 or GRCh38, whereas all downstream analyses used GRCh38. Because rsIDs are the same in both builds, every variant was identified by rsID, and SNP positions were taken from the GRCh38 reference panel rather than from the GWAS files. For GRCh37 files lacking rsIDs, rsIDs were assigned by matching chromosome, position and the unordered allele pair to the 1000 Genomes Phase 3 GRCh37 reference data provided on the MAGMA website (g1000_eur, g1000_eas and g1000_sas), using the ancestries included in each GWAS. The allele pair was unordered because files differ in which allele is reported as the effect allele. Positions matching more than one rsID were discarded. Variants were retained if they had a valid rsID and 0 < P ≤ 1. MAGMA removes all copies of duplicated SNPs by default. To keep SNPs that were simply listed twice, identical duplicates were collapsed to one record, and duplicates with conflicting P values or sample sizes were removed. Per-SNP sample sizes were used where available, as MAGMA recommends when sample size varies between SNPs; otherwise the total sample size was used. For the multi-ancestry Parkinson’s disease GWAS, fixed-effect P values were used, because random-effects P values penalize between-ancestry heterogeneity and therefore attenuate ancestry-specific signals. No variants were removed on the basis of P value, because MAGMA requires genome-wide summary statistics.

MAGMA estimates linkage disequilibrium (LD) between SNPs from a reference panel, which must match the ancestry and genome build of each GWAS. The reference panels distributed with MAGMA are on GRCh37, so we built GRCh38 panels from the 1000 Genomes Project high-coverage data (3,202 samples; PMID: 36055201), obtained in PLINK 2 format from the PLINK 2 resources page, using PLINK 2 (v2.00a6; RRID:SCR_001757). For the European panel, offspring of trios and one further second-degree relative (KING kinship ≥ 0.0884) were removed, leaving 524 unrelated individuals. For multi-ancestry GWAS, mixed panels were built following (68), with each ancestry represented in proportion to its share of the GWAS effective sample size, and kinship filtering was repeated on the combined panel. Variants with duplicated or missing identifiers or with minor allele frequency < 0.01 were removed.

Each rat tissue contributed three gene classes: sex effect, GHE, and SCE. MAGMA tests human genes, so rat genes were mapped to human orthologs as described above. Only one-to-one orthologs were kept, to avoid assigning one rat signal to several human genes. MAGMA tests genes rather than individual SNPs, so SNP-level GWAS results were first aggregated into gene-level association statistics. SNPs were assigned to genes using the GRCh38 gene locations provided on the MAGMA website (NCBI38), and a P value for each gene was computed from the P values of its SNPs with MAGMA (v1.10), using the matched LD reference panel and per-SNP sample sizes. To test whether DEGs in rat tissues are associated with a disease, each of the 13 GWAS was tested against the gene sets of its matched tissue with MAGMA competitive gene set analysis using default settings, giving 39 tests. P values were corrected by the Benjamini–Hochberg method across these tests.

Genes expressed in a tissue may be associated with diseases of that tissue regardless of sex bias, which could produce an enrichment that is not specific to differential expression. Each tissue-matched gene set was therefore also tested conditional on a background of all genes analyzed in the differential expression model from which it was derived. The background was entered as a covariate with the *--model condition-hide* function in MAGMA (69), so that each set was compared with the other genes in its background rather than with all genes in the genome. Conditional and unconditional P values were each corrected by the Benjamini–Hochberg method across the 39 tests, and a set was considered robust to tissue expression if FDR < 0.05 both before and after conditioning.

## Supplementary Figures

**Fig. S1.**
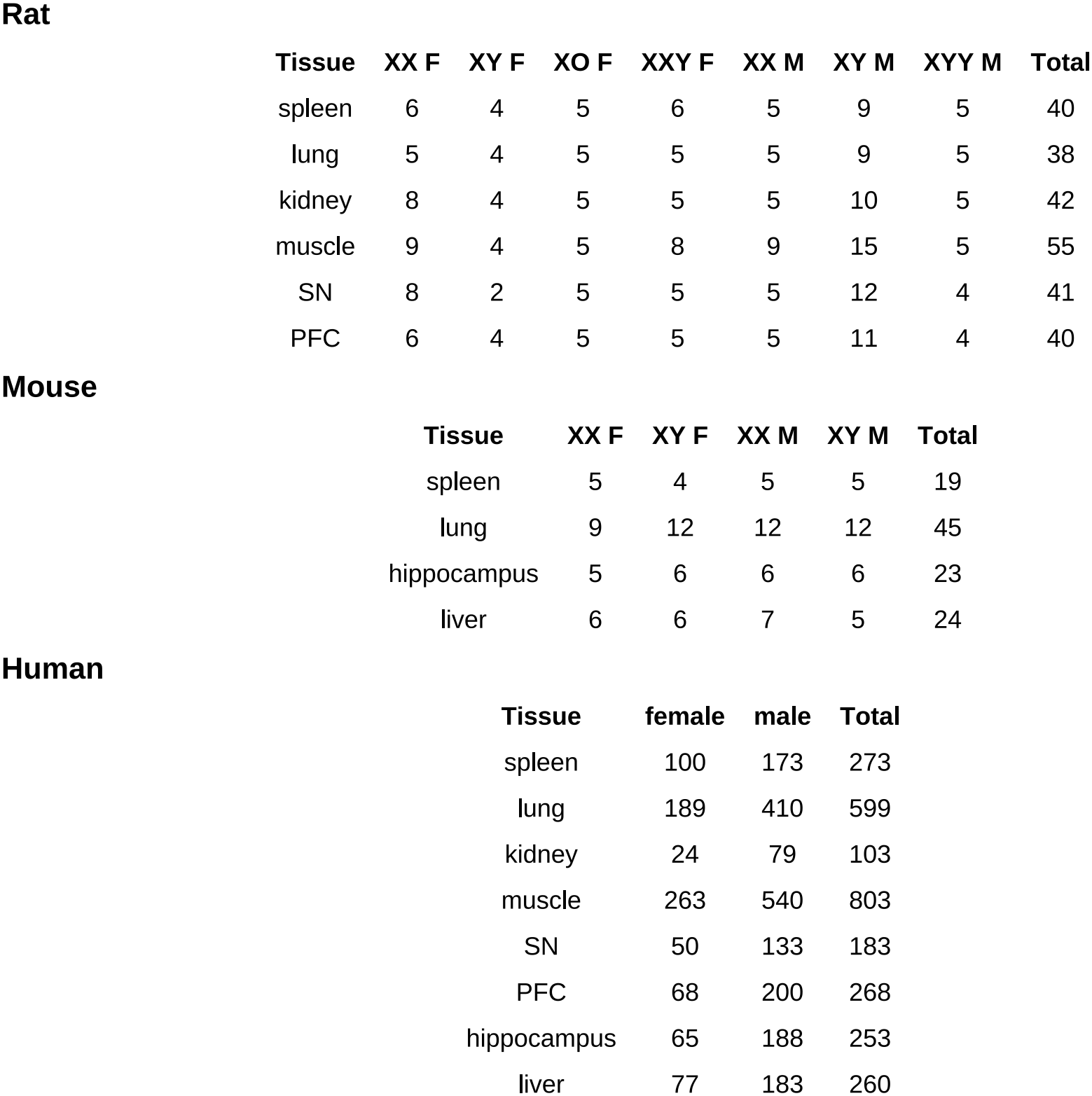
Sample sizes for each genotype, tissue, and species.

**Fig. S2.**
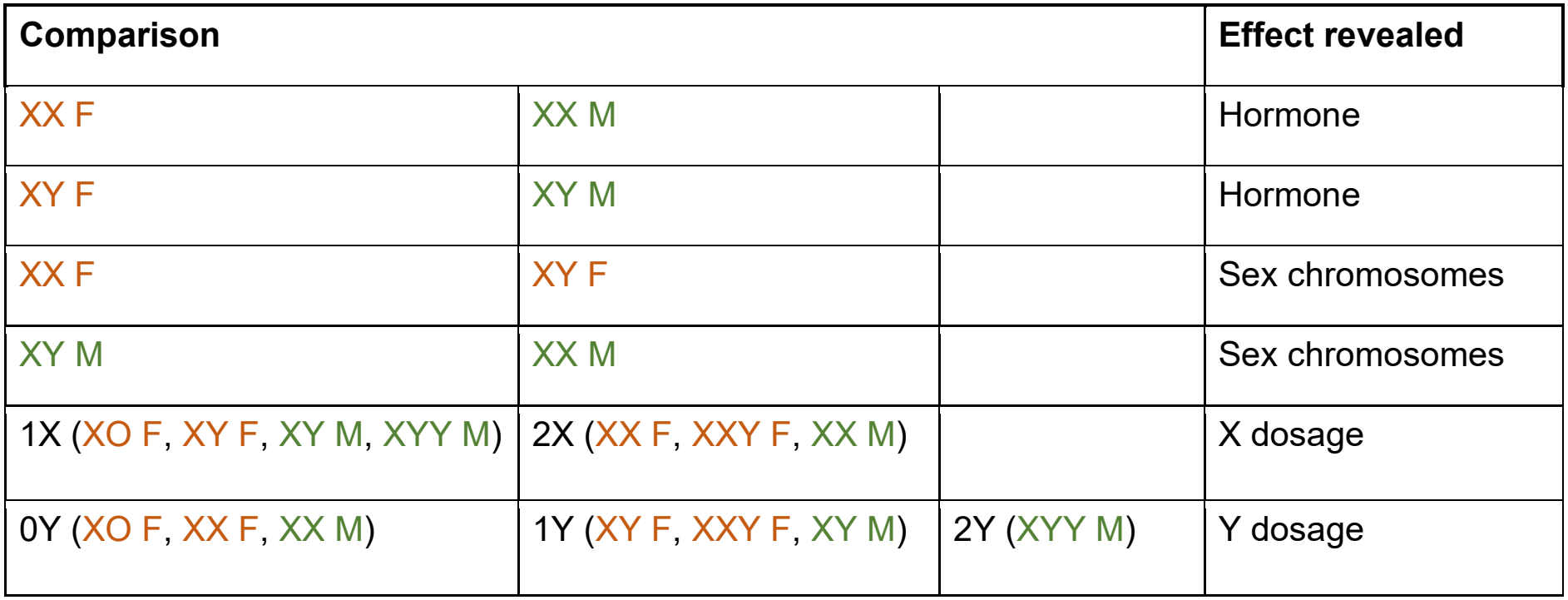
Effects revealed by comparison of FCG and SCA genotypes.

**Fig. S3.**
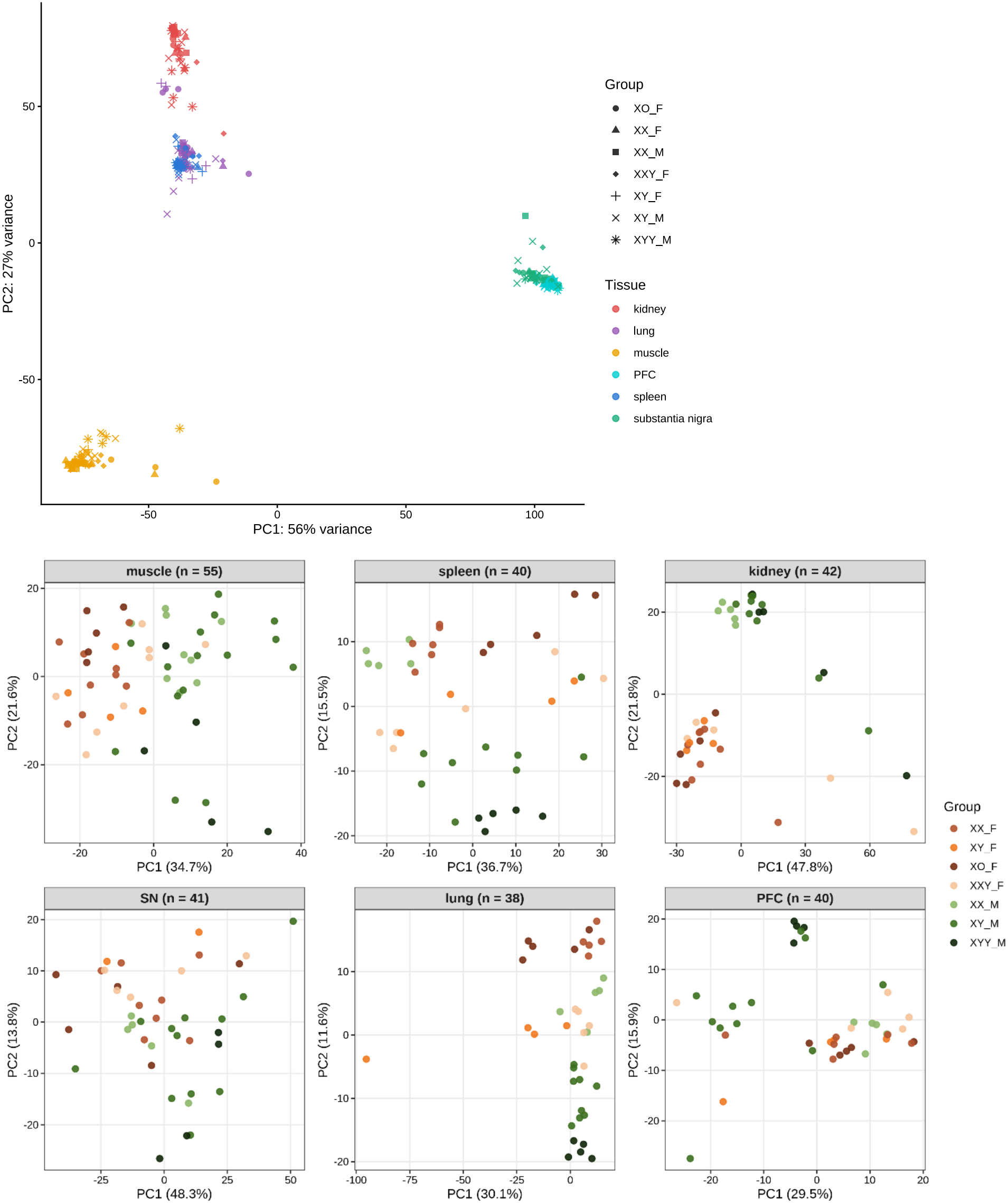
Principal component analysis (PCA) of all rat samples.

**Fig. S4.**
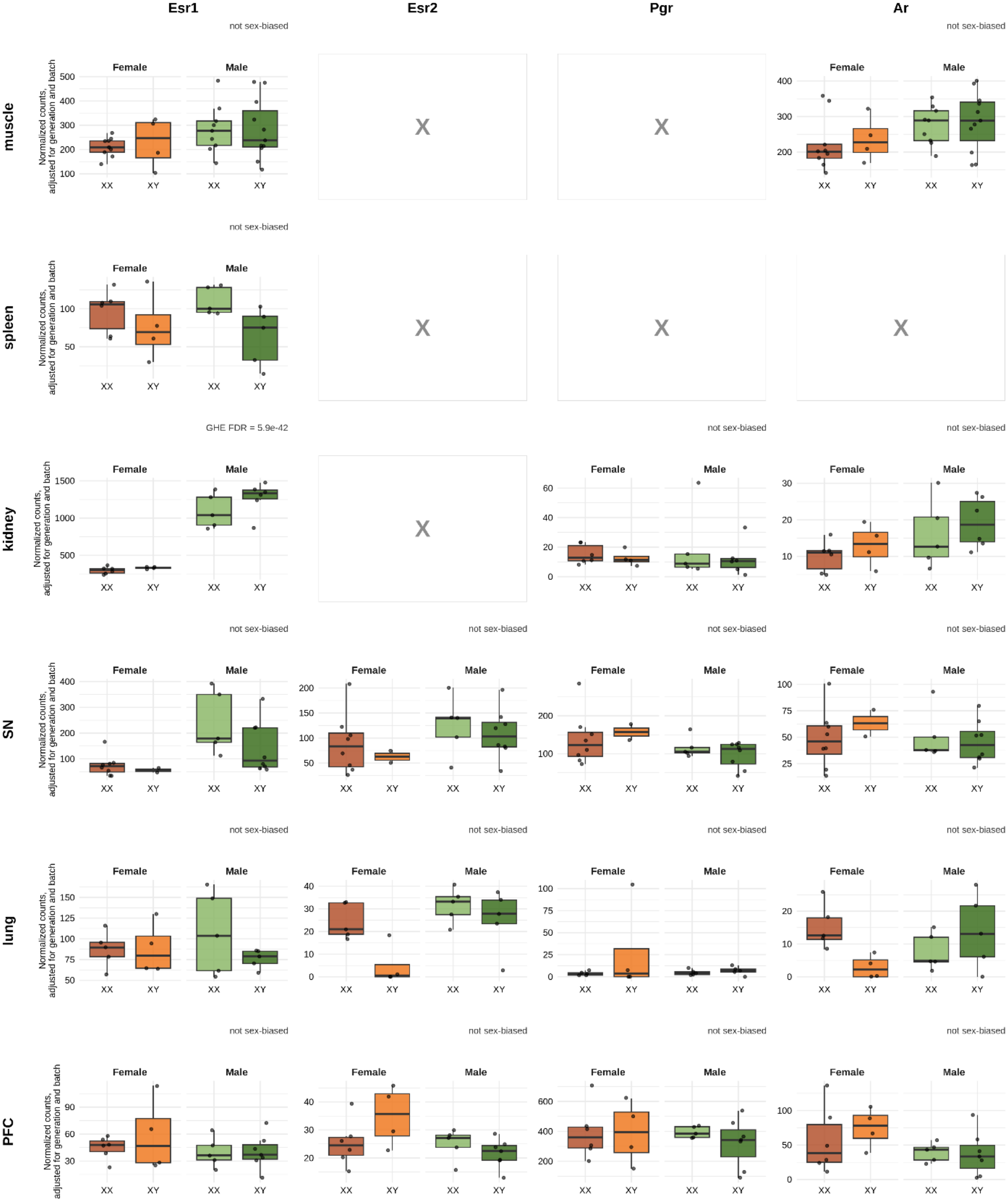
Boxplots of hormone receptor genes across the four core genotypes across tissues. Genes that were sex-biased display the false discovery rate (FDR) for gonadal hormone effect (GHE) on the top right of the boxplot, genes that were not sex-biased read accordingly. Rows are tissues and columns are HR genes. A blank panel with “x” appears for genes not detected in the tissue.

**Fig. S5.**
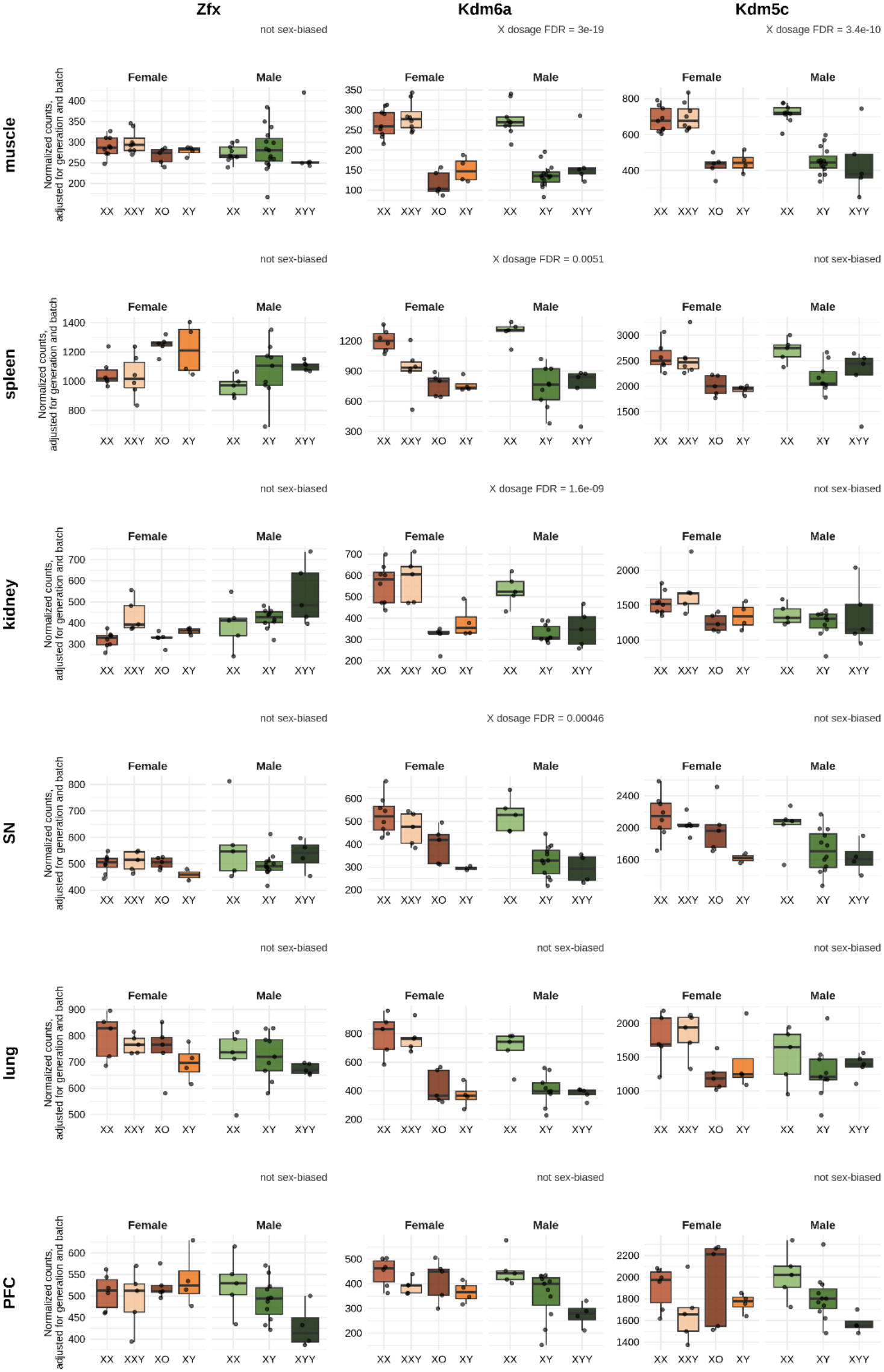
Boxplots of x-linked epigenetic modifier genes across all genotypes across tissues. Genes that were sex-biased display the false discovery rate (FDR) for sex chromosome effect (SCE) on the top right of the boxplot, genes that were not sex-biased read accordingly. Rows are tissues and columns are x-linked epigenetic modifiers.

**Fig. S6.**
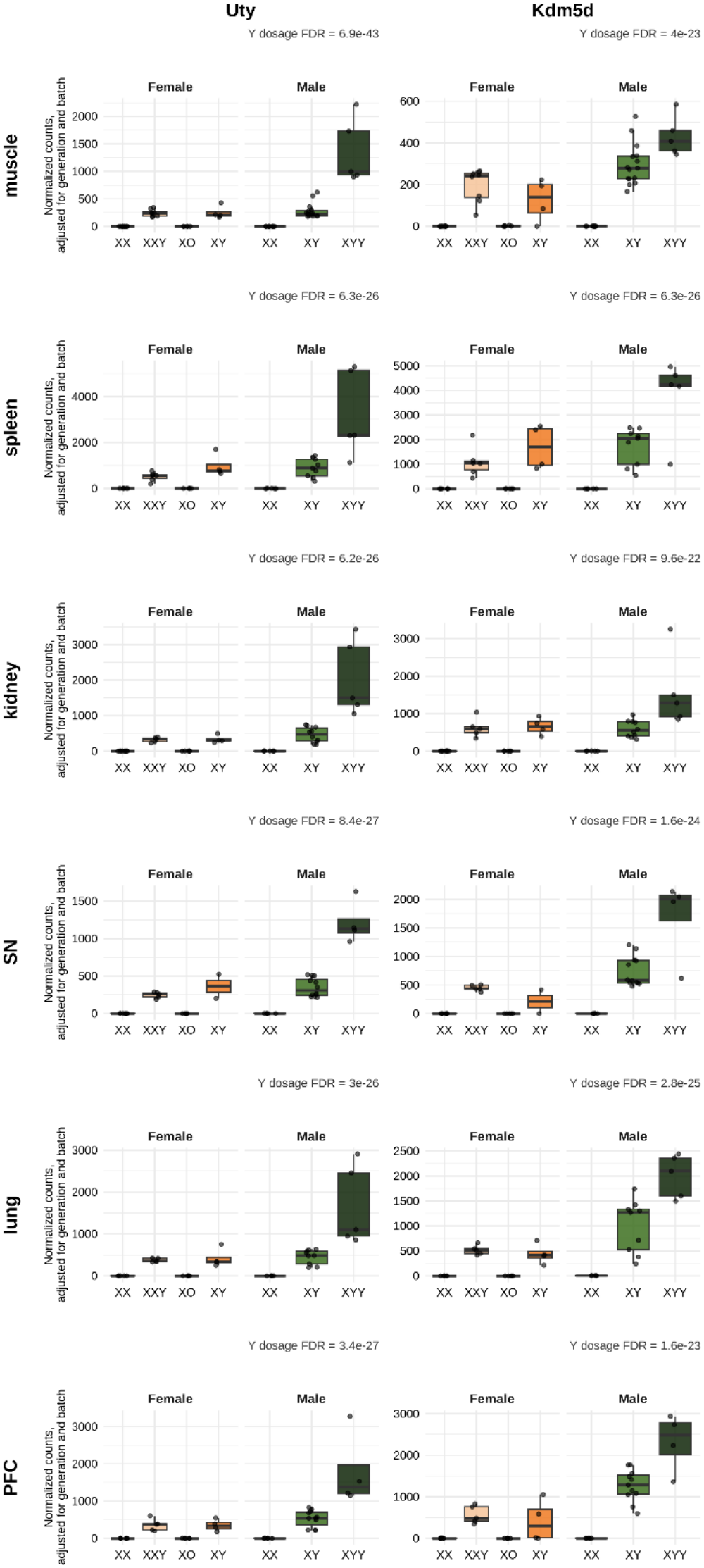
Boxplots of y-linked epigenetic modifier genes across all genotypes across tissues. Genes that were sex-biased display the false discovery rate (FDR) for sex chromosome effect (SCE) on the top right of the boxplot. Rows are tissues and columns are y-linked epigenetic modifiers.

**Fig. S7.**
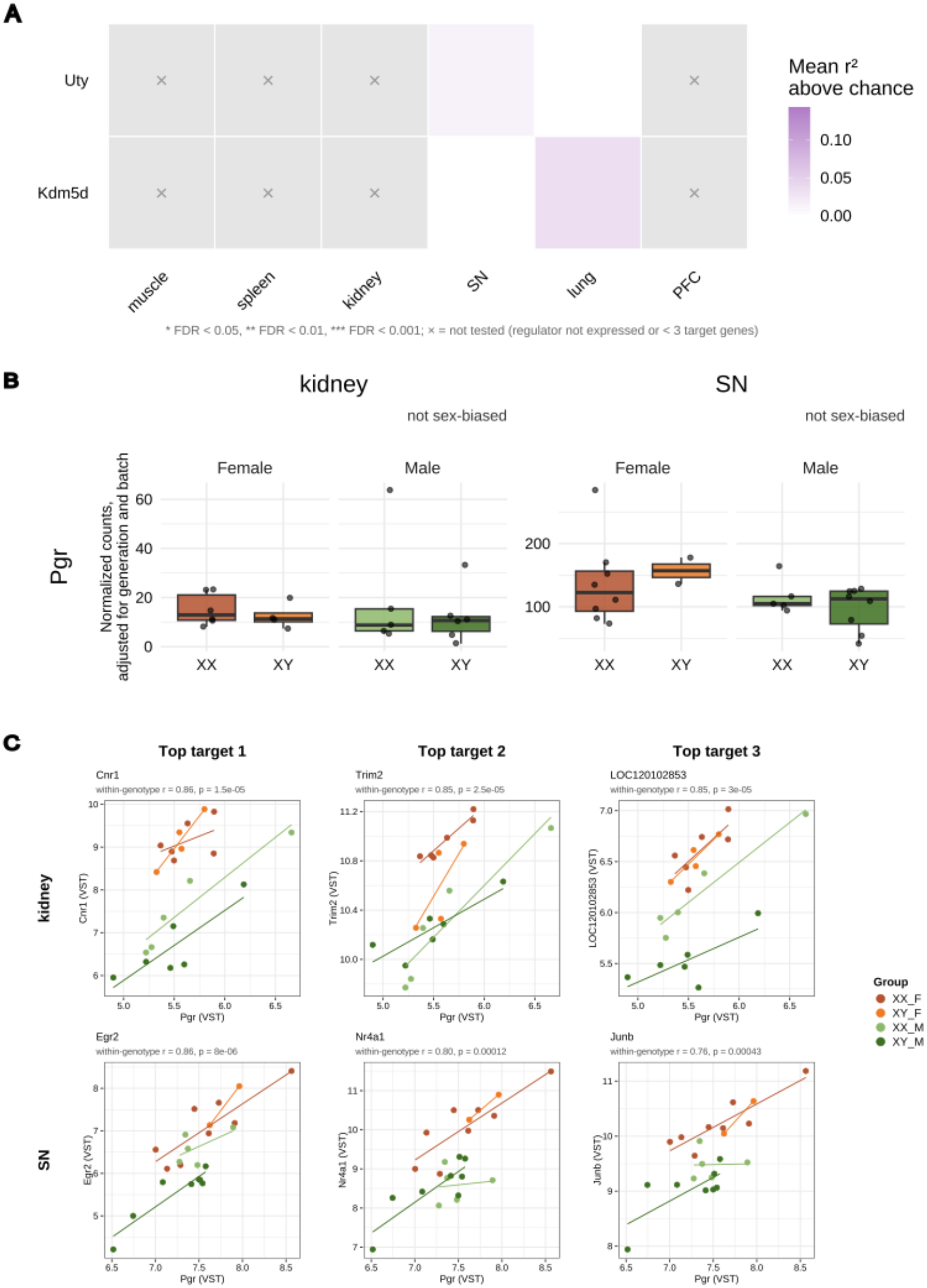
Correlations between **(A)** Y-linked transcriptional modifiers and Y dosage DEGs across rat tissues (no significance) **(B)** *Pgr* expression levels in kidney and SN, with **(C)** the top three correlated GHE DEGs in kidney and SN.

**Fig. S8.**
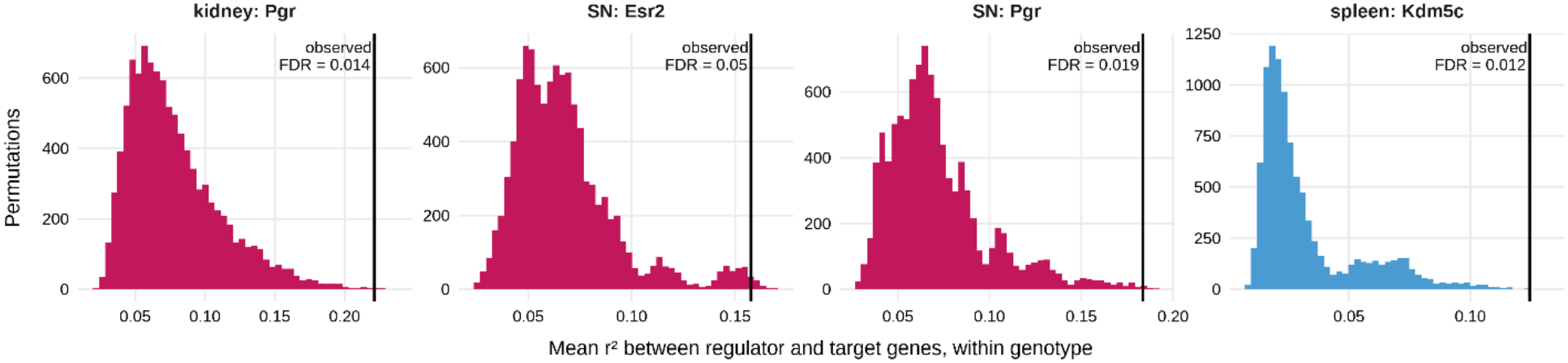
Permutation test for the four significant correlations between HR (*Pgr* in kidney and SN, *Esr2* in SN) and GHE DEGs as well as sex-linked transcriptional modifier (*Kdm5c*) and X dosage DEGs in spleen.

**Fig. S9.**
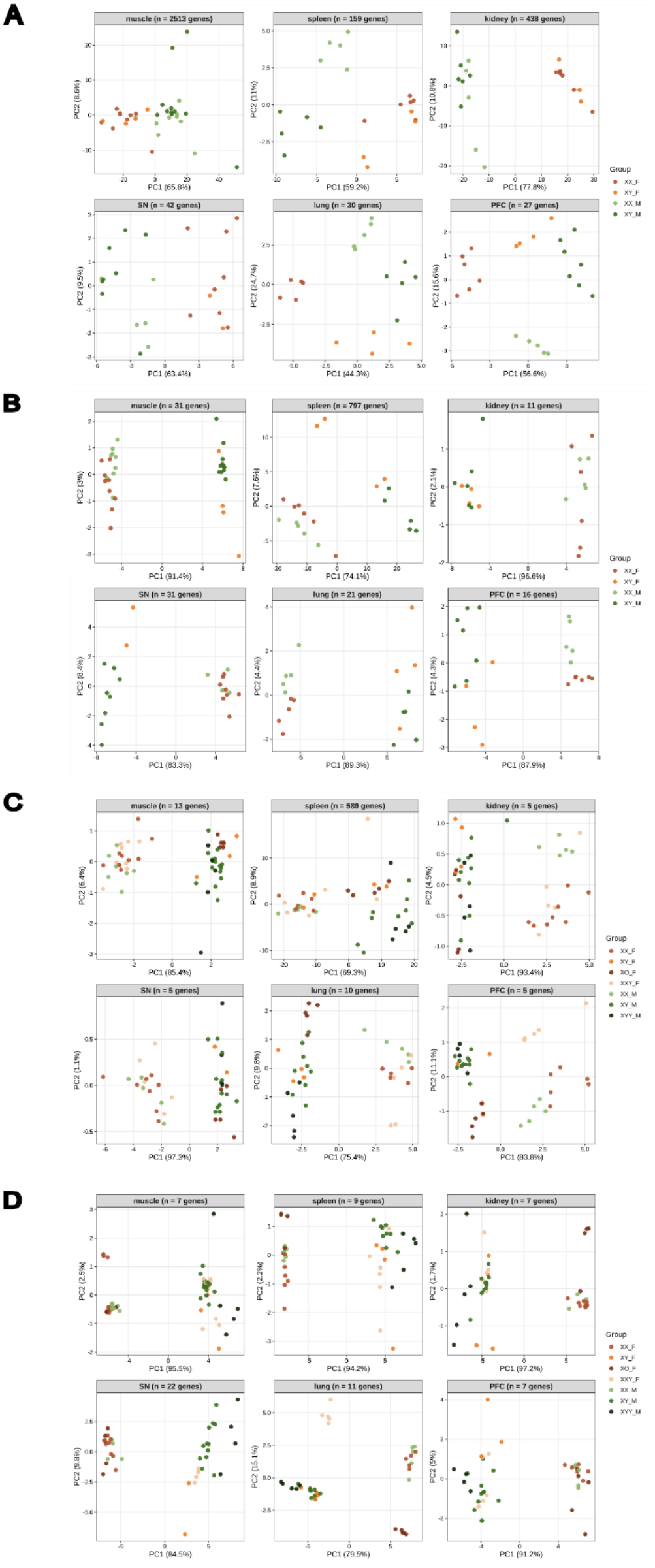
Principal component analysis (PC1 and PC2 of top 500 variable genes) of **(A)** GHE, **(B)** SCE, **(C)** X dosage effect, and **(D)** Y dosage effect DEGs across rat tissues adjusted for batch and generation.

**Fig. S10.**
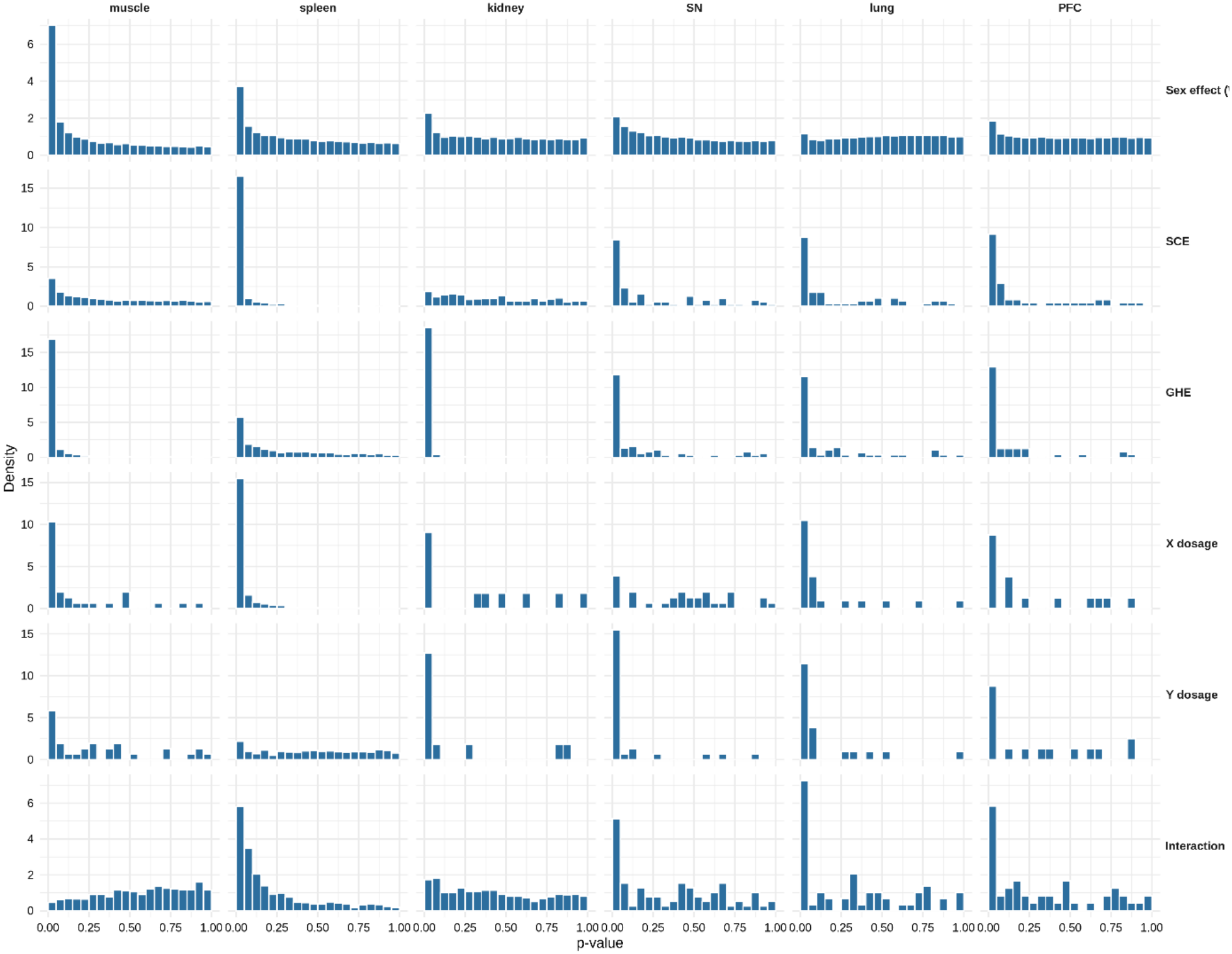
Histograms show the distribution of raw p-values for each comparison across rat tissues. WT sex-effect (defining the WT sex-biased gene set, sb-genes), sex chromosome effect (SCE), gonadal hormone effect (GHE), X-chromosome dosage effect, Y-chromosome dosage effect, and the gonads×chromosomes interaction tested across the six tissues examined in this study. All comparisons except the WT sex-effect were restricted to sb-genes identified within each tissue. Y-axes show density of genes within the p-value bin. A distribution enriched near p = 0 indicates evidence of true differential expression; a uniform or right-skewed distribution suggests limited or no detectable signal for that comparison in that tissue.

**Fig. S11.**
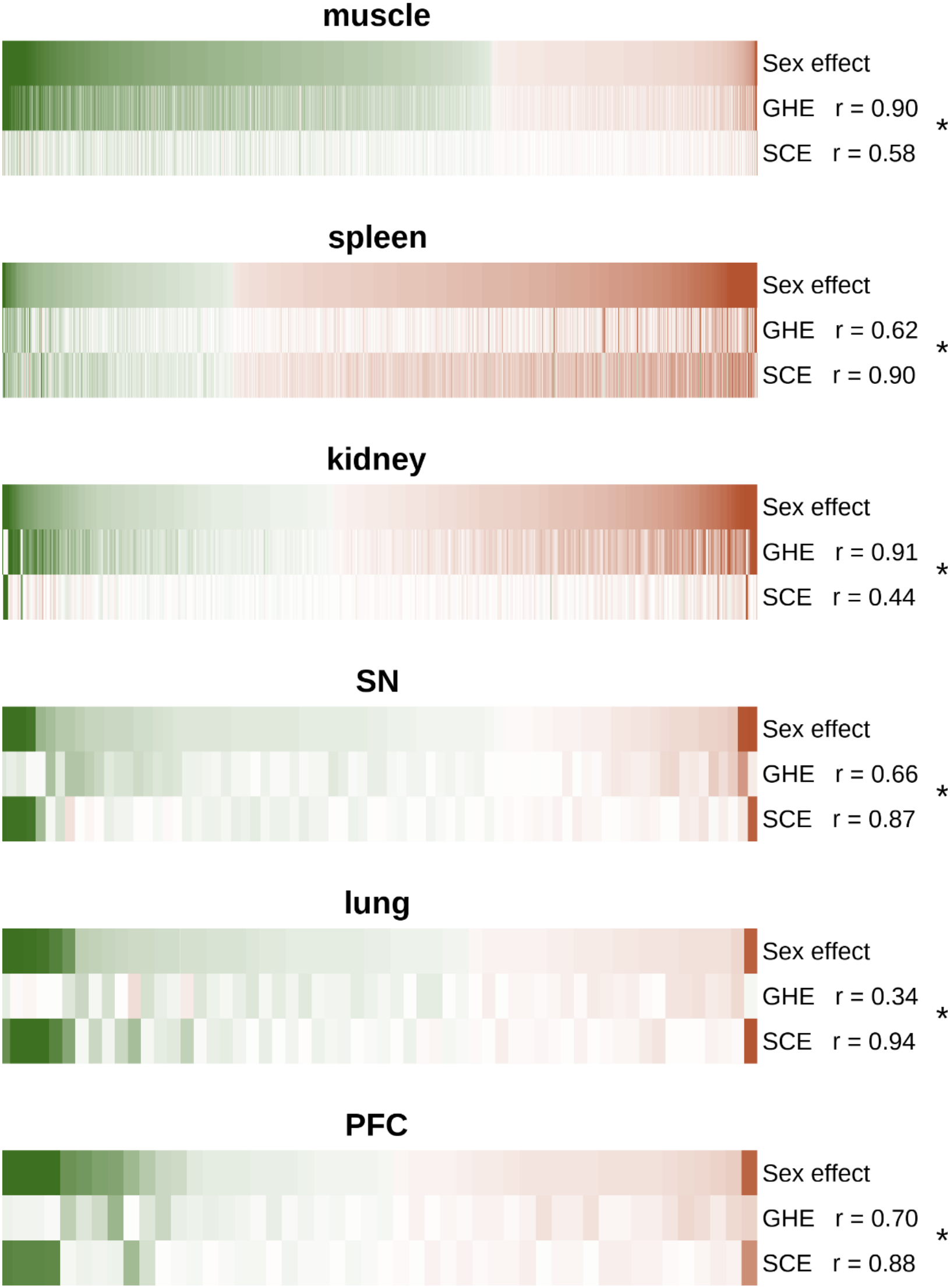
Heatmaps of effect sizes (log_2_FC) of all sex-biased genes in wildtype rats, with GHE and SCE in rats at corresponding genes, regardless of their significance across GHE and SCE. Steiger p values denoted on the right, with asterisks indicating a significant difference between the association of sex effect vs GHE and sex effect vs SCE. Corresponding to autosomal genes in Fig. 1C. Full results in Table S3.

**Fig. S12.**
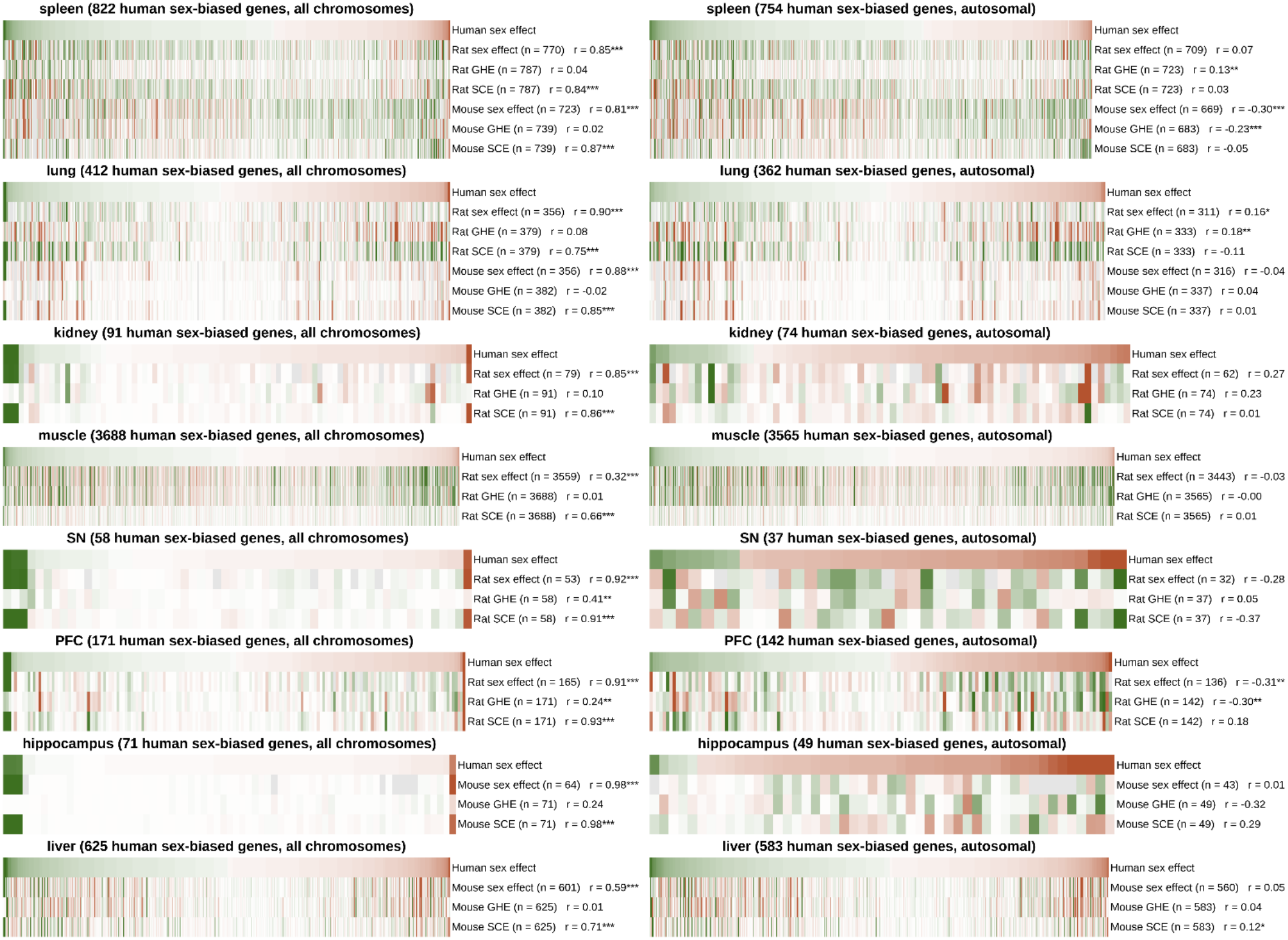
Heatmaps of effect sizes (log_2_FC) of all (left) and autosomal (right) human sex-biased genes (GTEx, FDR < 0.05), with the GHE and SCE of their one-to-one rat and mouse orthologs, regardless of significance in the rodent comparisons. Row labels give the number of genes with a rodent value (n) and the Pearson correlation (r) between the human sex effect and the rodent GHE or SCE effect. Asterisks denote significant correlations (Benjamini–Hochberg FDR across tissues and rows: * < 0.05, ** < 0.01, *** < 0.001). Steiger’s tests comparing GHE and SCE correlations are provided in Supplementary Table S5. Orange is upregulated in females and green is upregulated in males (gonadal sex for GHE and chromosomal sex for SCE).

**Fig. S13.**
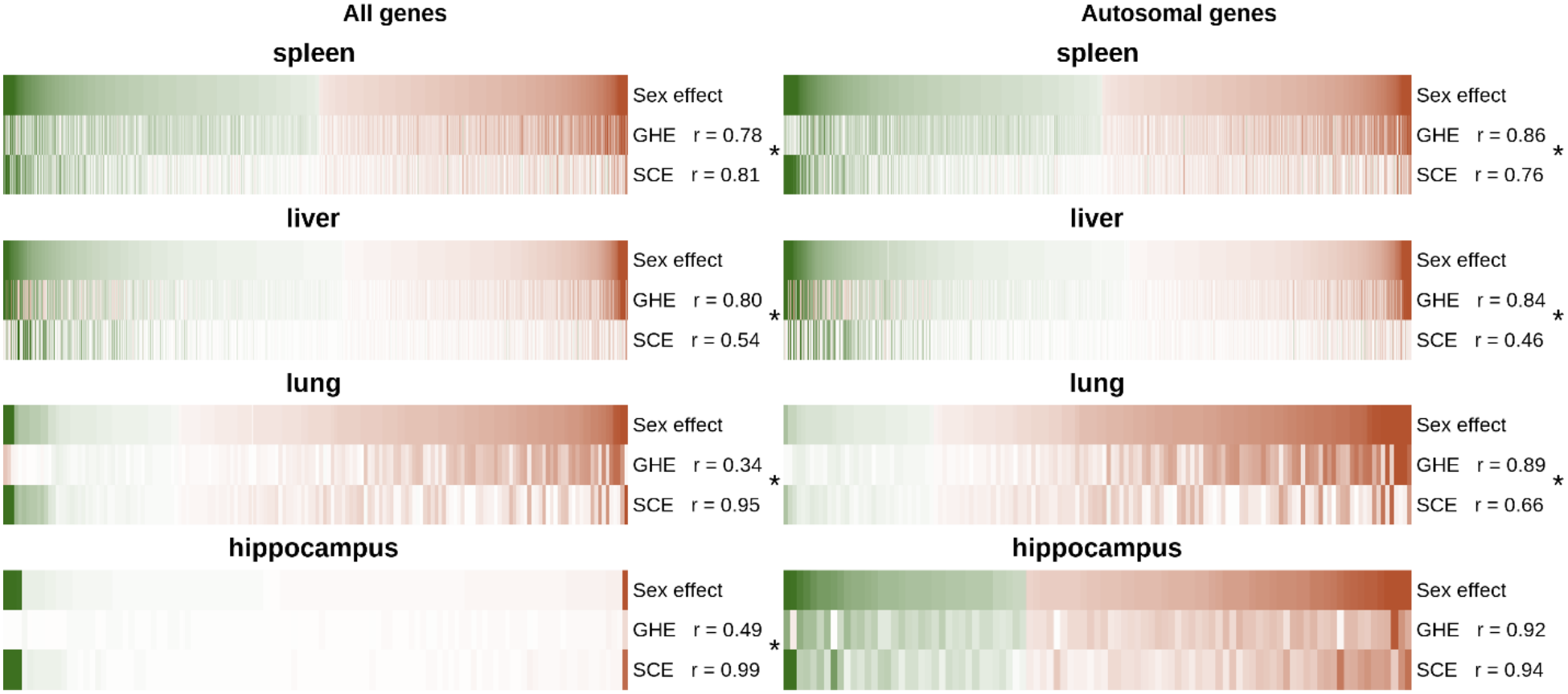
Heatmaps of effect sizes (log2FC) of all (left) and autosomal (right) sex-biased genes in XXF and XYM mice, with GHE and SCE at corresponding genes, regardless of their significance across GHE and SCE. Steiger p values denoted on the right, with asterisks indicating a significant difference between the association of sex effect vs GHE and sex effect vs SCE.

**Fig. S14.**
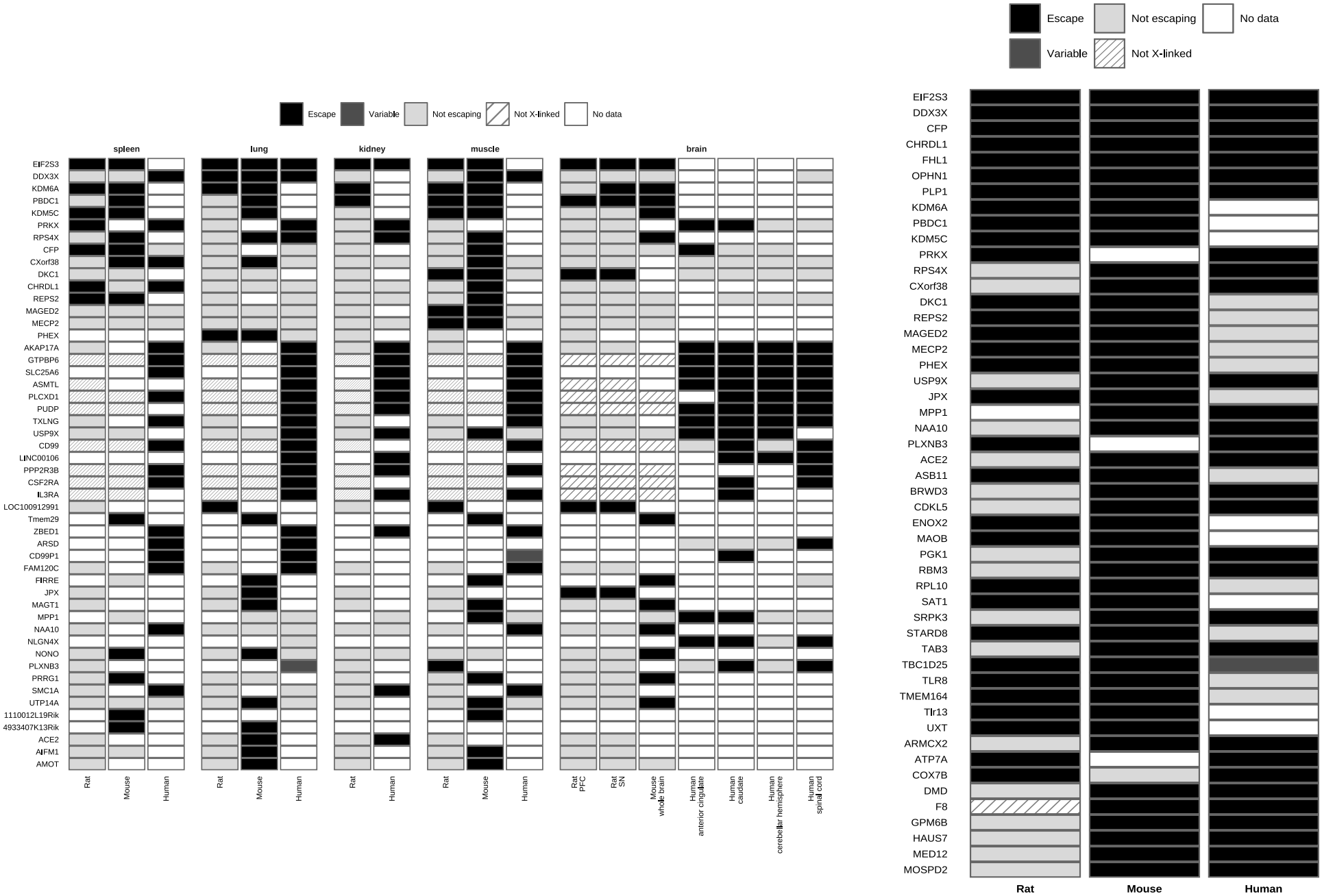
XCI escape across tissues and species. Left: in matched tissues, top 50 escape genes. Genes are ranked by the number of tissues in which they escape in all three species, then in at least two species. Right: Any XCI escapee gene in any tissue per species. All genes are listed in Supplementary Table S6. Dark grey, variable escape (human: escape status differs between the three females); striped, not X-linked in that species (for example, rodent orthologs of human pseudoautosomal genes, located on autosomes in rat and mouse).

**Fig. S15.**
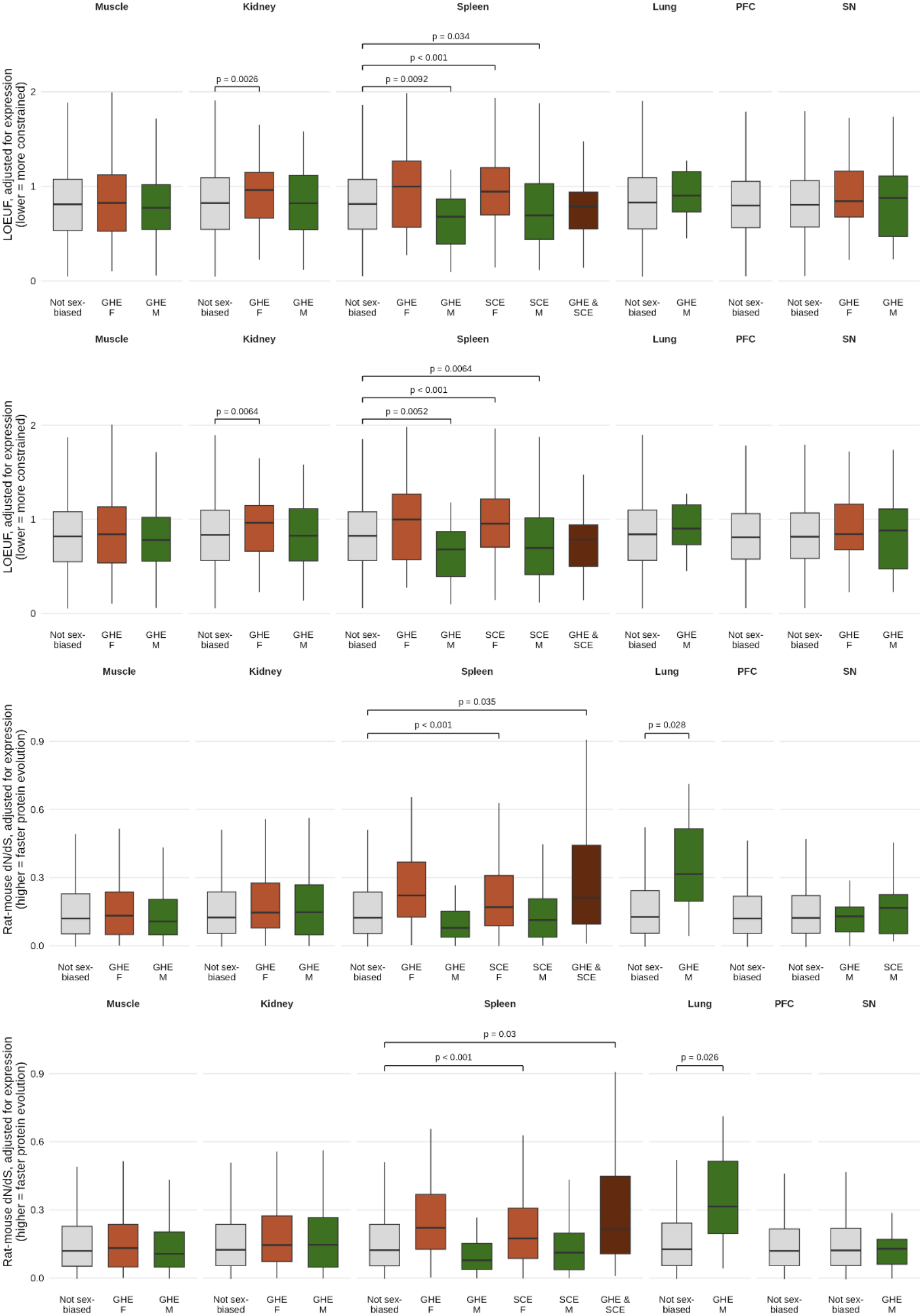
Evolutionary constraint across tissues. Top to bottom: Human LOEUF across all chromosomes, Human LOEUF across autosomes, mouse dN/dS across all chromosomes, mouse dN/dS across autosomes.

**Fig. S16.**
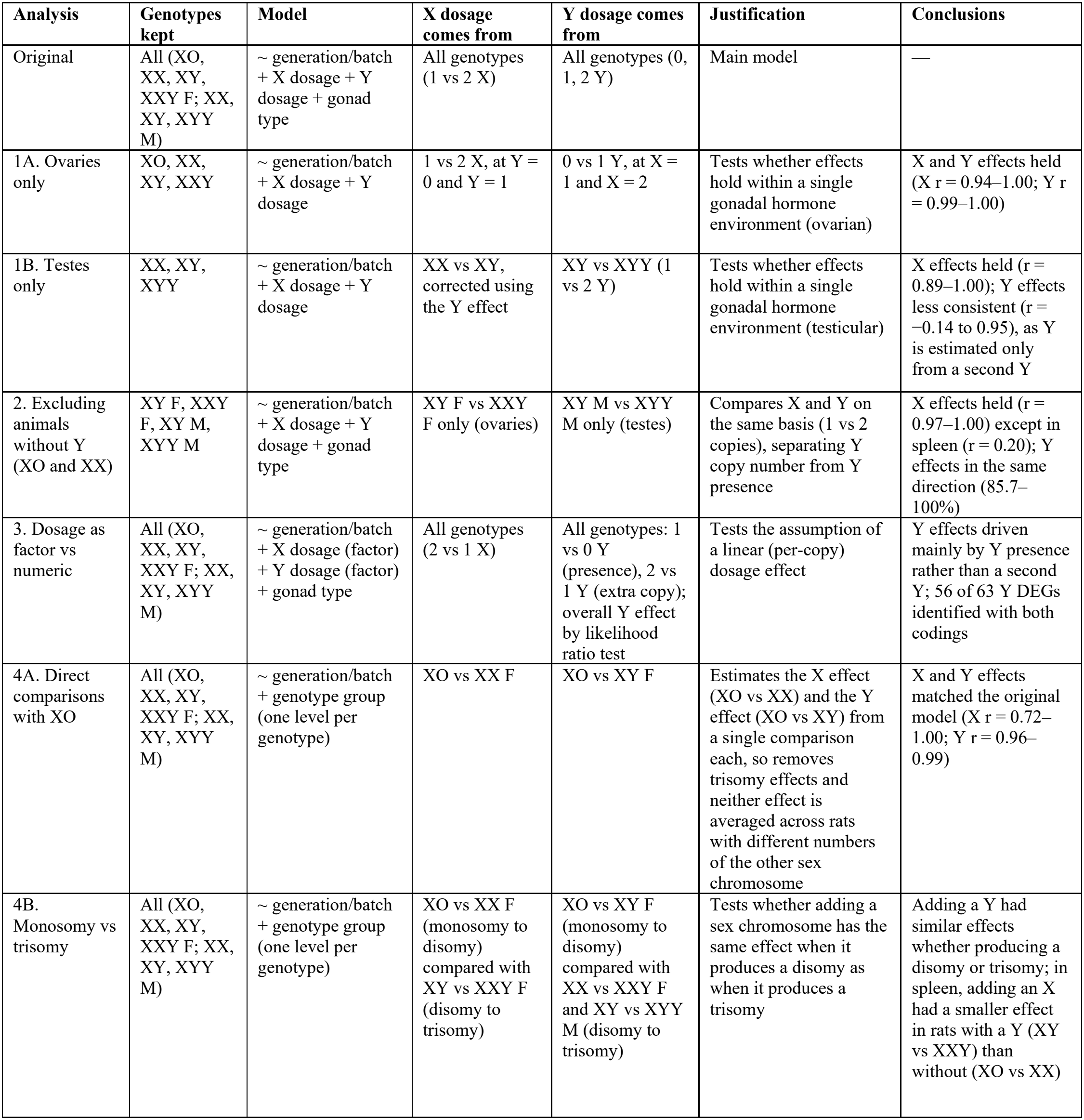
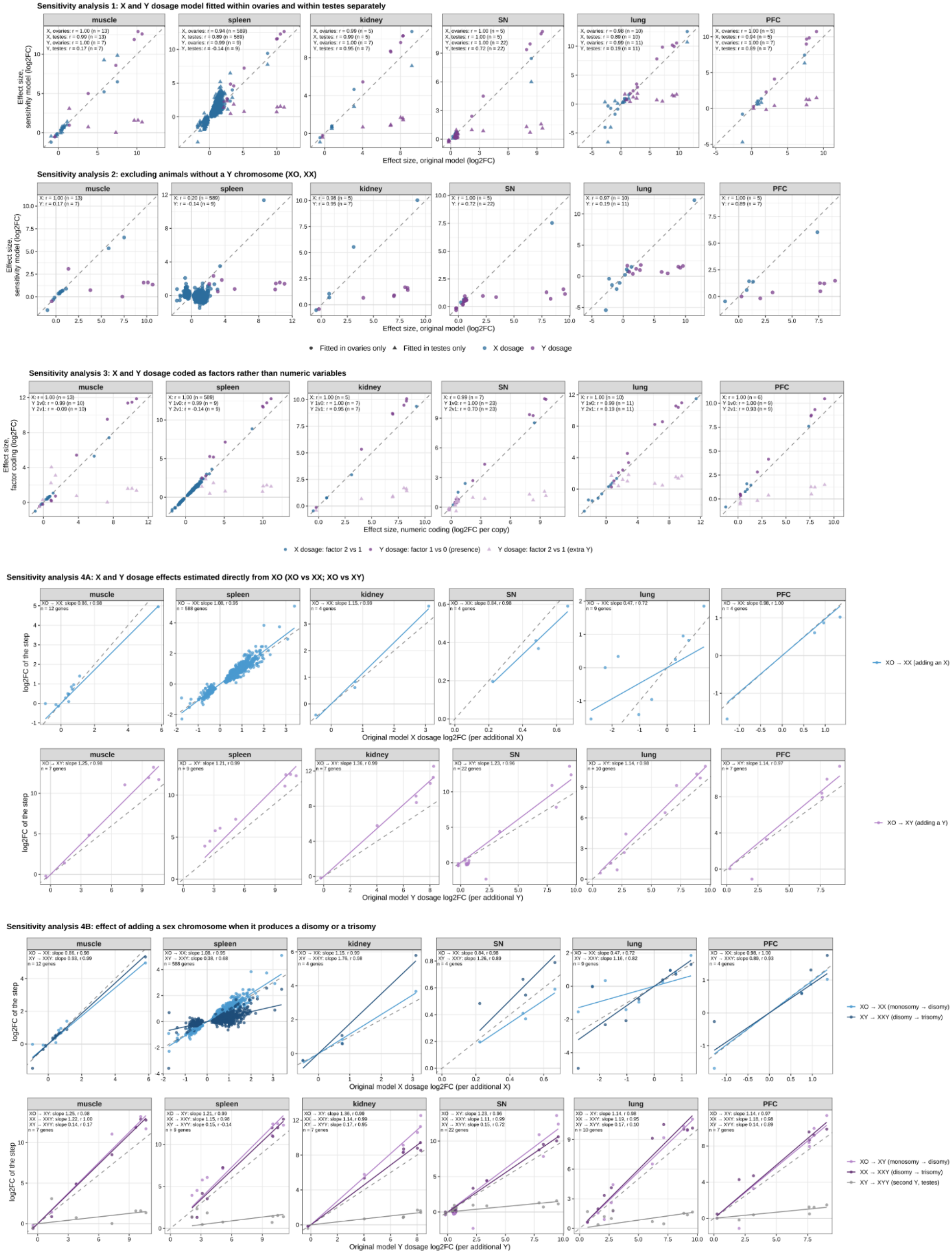
Sensitivity analyses for X and Y dosage effects. Effect sizes (log2FC) of X dosage DEGs (blue) and Y dosage DEGs (purple) from the original model (x-axis) compared with those from each sensitivity model (y-axis), shown separately for each tissue (sensitivity analyses 1, 2 and 4); for sensitivity analysis 3, genes significant in either the original or the sensitivity model are shown. Top panel is sensitivity analysis one: the model was fitted separately in animals with ovaries (1A, circles) and animals with testes (1B, triangles). Second panel is sensitivity analysis two: the model was fitted after excluding animals without a Y chromosome (XO and XX). In analyses one and two, n is the number of X or Y dosage DEGs from the original model in that tissue, and each DEG is plotted with its effect size from the sensitivity model. For sensitivity analysis three, the main model was refitted with X and Y dosage coded as factors rather than numeric variables. Effect sizes from the original model (numeric coding; x-axis; log2FC per copy) are compared with the model that treats dosage as a factor (X, two vs one copies (blue); Y presence, one vs zero copies (dark purple circles); and additional Y, two vs one copies (light purple triangles). In sensitivity analysis three, n is the number of genes significant in either model (for Y, significant with numeric coding or the factor likelihood ratio test); the same Y genes are shown for both Y contrasts. Genotypes, models and the comparisons contributing to each effect are given in the table above. Generation/batch levels absent from a subset were dropped. The dashed line indicates y = x, and Pearson correlation coefficients (r) are shown for each effect. For sensitivity analysis four, the model was refitted with genotype group as a factor (one level per genotype, e.g. XX rats with ovaries), and individual genotype comparisons were extracted. In 4A, X and Y dosage effects were estimated directly from XO rats, by adding an X (XO vs XX; blue) or a Y (XO vs XY; purple). In 4B, each step of adding a sex chromosome is shown, comparing steps that produce a disomy (XO vs XX, XO vs XY; light) with steps that produce a trisomy (XY vs XXY, XX vs XXY; dark) or a second Y (XY vs XYY, testes; grey). In analysis four, n is the number of X or Y dosage DEGs (excluding Xist) from the original model in that tissue; colored lines are regressions through the origin, with slopes (relative to the original per-copy effect) and r shown for each comparison.

**Fig. S17.**
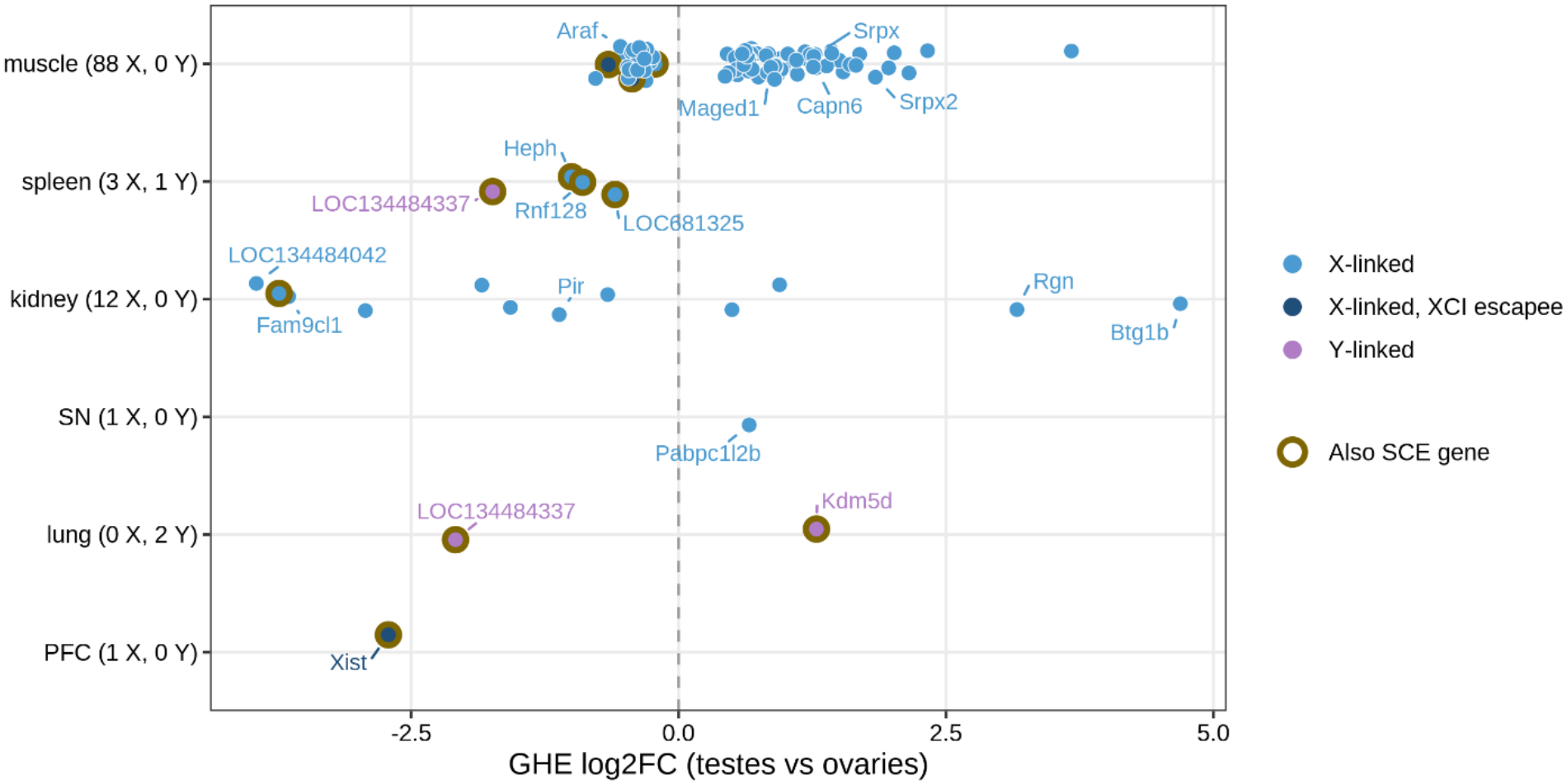
Sex-linked genes regulated by GHE in rat tissues.

